# Myosin XVI is associated with peroxisomal proteins and influences intracellular peroxisome distribution

**DOI:** 10.64898/2026.12.16.774586

**Authors:** Johara Qadi, Layla Saied, Naama Wiesel-Motiuk, Oded Kleifeld, Arnon Henn

**Affiliations:** Faculty of Biology, Technion-Israel Institute of Technology, Haifa, Israel

**Keywords:** Myosin XVI (Myo16), peroxisome positioning, unconventional myosin motors, AAA+ ATPase (LonP2/VWA8), WAVE1/Arp2/3 actin remodeling

## Abstract

Myosin XVI (Myo16) is a vertebrate-specific unconventional myosin with established roles in actin remodeling, yet its cytoplasmic organelle-associated functions remain poorly defined. Using domain-resolved co-immunoprecipitation coupled with quantitative mass spectrometry, we mapped the Myo16 interactome and detected known Myo16-associated actin- and phosphatase-related modules. Notably, our analysis also identified two unreported Myo16-associated AAA+ ATPases: the peroxisomal/mitochondrial ATPase VWA8 via its N-terminal ankyrin-repeat domain and the peroxisomal Lon protease LonP2, whose enrichment depended on the Myo16 C-terminal tail. Reflecting this organellar association, endogenous Myo16 formed perinuclear and cytoplasmic puncta that colocalized with peroxisomal markers in SK-N-SH neuroblastoma and HepG2 hepatocellular carcinoma cells. In U2OS osteosarcoma cells, overexpression of a tail-deleted Myo16 construct, but not full-length or ankyrin-deleted Myo16, caused prominent perinuclear peroxisome clustering. We reproduced this phenotype using independent protein tags and peroxisomal markers, supporting a role for the Myo16 C-terminal tail in maintaining normal peroxisome distribution. AlphaFold 3 modeling identified a low-confidence candidate interface between the Myo16 tail and LonP2 but none with VWA8. Together, these findings identify Myo16 as an unrecognized candidate regulator of intracellular peroxisome distribution.

**Summary statement:** Domain-resolved proteomics identifies LonP2 and VWA8 as Myo16-associated AAA+ ATPases and links the Myo16 C-terminal tail to intracellular peroxisome distribution.

## Introduction

The myosin superfamily comprises at least 35 classes of actin-based mechanochemical motors that convert the energy of ATP hydrolysis into force and directed movement, underpinning processes as diverse as muscle contraction, cytokinesis, vesicle trafficking, and cell migration ^1^. The large majority of eukaryotic myosins belong to the ‘unconventional’ classes, which exclude the bipolar filament-forming class II myosins and are increasingly recognized not merely as transporters but as multidomain scaffolds that integrate mechanical force, membrane identity, and signaling inputs at specific subcellular locations ^2,3^. A defining theme in unconventional myosin biology is organelle specificity: individual classes associate preferentially with particular membrane compartments, coupling actin-based mechanics to the positioning, dynamics, and functional output of those organelles ^4^.

The clearest illustration of this principle is the class XIX myosin Myo19, a vertebrate-specific motor whose tail domain binds directly to the outer mitochondrial membrane and drives processive, plus-end-directed mitochondrial transport along actin filaments; Myo19 also stabilizes mitochondria–endoplasmic reticulum contacts and participates in mitochondrial fission ^5–9^. Analogous class V and class VII myosins drive actin-based transport of melanosomes, secretory vesicles, and endosomes in vertebrates ^10^, while the plant class XI myosins transport Golgi stacks, mitochondria, peroxisomes, and ER tubules along actin cables ^11–14^. In budding yeast, the class V myosin Myo2 uses the peroxisomal membrane protein Inp2 as a dedicated cargo adaptor to drive peroxisome segregation to daughter cells during cell division, establishing that specific actin-based myosin–peroxisome interactions are essential for organelle inheritance ^15^. Whether vertebrates similarly use a dedicated unconventional myosin for peroxisome positioning, in addition to the microtubule motors that dominate long-range peroxisome transport in mammalian cells, remains an open question ^11^.

Peroxisomes are single-membrane-bounded organelles present in virtually all eukaryotic cells, with a metabolic portfolio that belies their modest size (0.1–1 μm diameter). Their principal biochemical functions include the β-oxidation of very long-chain fatty acids (VLCFAs, >C22) and branched-chain fatty acids that cannot be processed by mitochondria, the de novo synthesis of ether-phospholipids and plasmalogens, the major phospholipid class of the brain, myelin sheath, and synaptic membranes, and the detoxification of hydrogen peroxide and other reactive oxygen species (ROS) produced as obligate by-products of oxidative metabolism ^16,17^. Peroxisomes are increasingly implicated in neuroinflammation, and their dysfunction exacerbates the pathology of metabolic diseases and neurodegenerative conditions ^18,19^. Peroxisome biogenesis and matrix protein import depend on more than 20 *PEX* genes ^20^. Matrix proteins are targeted by a C-terminal peroxisome targeting signal type 1 (PTS1, recognized by the receptor Pex5) or an N-terminal PTS2 motif (recognized by Pex7), and are imported by a docking complex organized around Pex14 ^21^. Protein quality control within the peroxisomal matrix is maintained by the Lon protease LonP2, an AAA+ ATPase that selectively degrades oxidatively damaged proteins and is upregulated under conditions of elevated ROS ^22,23^.

Appropriate intracellular peroxisome distribution requires active, regulated motility ^11^. In mammalian cells, long-range bidirectional peroxisome transport occurs predominantly along microtubules, driven by kinesin and dynein motors that engage the organelle in part via Pex14, which competes with the Pex5 import receptor for occupancy of its cytoplasmic domain and thereby couples the import status of the organelle to its motility state ^24^. The Rho GTPase Miro1, an adaptor for both kinesin and dynein, additionally associates with peroxisomes and regulates their microtubule-dependent dynamics and membrane elongation ^25^. An actin-based short-range component also exists: RhoA, non-muscle myosin IIA, and ROCK II associate with the peroxisomal membrane, and constitutively active RhoA decouples peroxisomes from microtubules and promotes their actin-dependent anchorage, influencing peroxisome clustering and size distribution ^26^. Recent work in plant cells has further revealed that the Arp2/3 complex and its activator NAP1, a WAVE regulatory complex subunit, localize to a dedicated peroxisomal surface domain and are required for pexophagy, establishing a direct functional link between WAVE–Arp2/3-mediated branched actin nucleation and peroxisome homeostasis ^27^. Despite these advances, the identity of a specific mammalian unconventional myosin that positions or tethers peroxisomes along actin, analogous to yeast Myo2 or plant myosin XI, remains unknown. This gap is consequential for neurons, where peroxisomes must be actively distributed into geometrically complex processes extending hundreds of micrometers from the soma, and where local peroxisomal ROS buffering and plasmalogen supply are essential for synaptic membrane integrity and function ^18,28^.

Myosin XVI (Myo16), a vertebrate-specific unconventional myosin first identified in migrating cerebellar granule neurons ^29^, is distinguished by a unique domain architecture and predominantly neural expression pattern. The predominant isoform, Myo16b (∼206 kDa), comprises an N-terminal pre-motor extension of seven ankyrin repeats (Myo16Ank) with sequence similarity to the myosin phosphatase targeting subunit MYPT1, a conserved motor domain, a single IQ motif, and an extensive C-terminal tail that is largely intrinsically disordered and undergoes intramolecular interaction with Myo16Ank in a molten-globule-like conformation that may regulate autoinhibition and subcellular availability ^30,31^. The ankyrin domain directly binds and inhibits the catalytic subunits of protein phosphatase 1 (PP1cα and PP1cδ, *K*_D_ ∼540–600 nM), linking Myo16 to the regulation of PP1-dependent substrates, including myosin regulatory light chain ^30^. In the cytoplasm, Myo16b serves as a phosphorylation-dependent signaling scaffold: Fyn kinase-mediated tyrosine phosphorylation of the tail enables simultaneous recruitment of PI3K (p85) and the WAVE regulatory complex (WRC), activating Arp2/3-driven branched actin polymerization downstream of receptor signaling ^32^. In cerebellar Purkinje cells, Myo16 localizes to dendritic spines, and its loss accelerates F-actin turnover and reduces presynaptic vesicle numbers, establishing a physiological role in synaptic actin remodeling ^33^. In the nucleus, Myo16b concentrates in S-phase-associated euchromatic compartments enriched in polymerized actin, profilin, and PCNA; its levels are cell-cycle regulated, and its depletion disrupts S-phase progression, implicating Myo16 in nuclear actin dynamics during DNA replication ^34,35^. Genetic deletions and sequence variants in Myo16 are associated with autism spectrum disorder, intellectual disability, microcephaly, schizophrenia, and bipolar disorder ^36,37^. Despite this broad functional portfolio, the cytoplasmic interactors of Myo16 beyond the established WAVE/PI3K and PP1c modules have not been systematically explored, nor has the question of whether Myo16 participates in cytoplasmic organelle biology been investigated. Here, using domain-resolved co-immunoprecipitation coupled with quantitative mass spectrometry, we investigated Myo16 cytoplasmic interactome and identified domain-dependent association with two organelle-associated AAA+ ATPases: the peroxisomal Lon protease LonP2 (via the C-terminal tail) and the dual peroxisomal/mitochondrial protein VWA8 (via the ankyrin domain). We further show that endogenous Myo16 forms punctate structures that colocalize with peroxisome markers in human neuroblastoma and hepatocellular carcinoma cells, and that overexpression of a tail-deleted Myo16 construct causes perinuclear clustering of peroxisomes in U2OS cells. These findings identify Myo16 as a candidate vertebrate-specific actin-based regulator of intracellular peroxisome distribution and support a model in which Myo16 contributes to actin-linked peroxisome positioning.

## Results

### Domain-resolved proteomics links Myo16 to organelle-associated AAA+ ATPases

To identify cytoplasmic interactors of Myo16 and map their binding to specific structural domains, we generated three EGFP-tagged constructs: full-length Myo16 (Myo16FL-EGFP), a construct with the N-terminal ankyrin-repeat pre-motor extension deleted (Myo16ΔANK-EGFP), and a construct lacking the C-terminal tail region (Myo16ΔTail-EGFP) (Fig. 1A). The ankyrin-repeat domain has previously been implicated in protein phosphatase 1 (PP1c) binding, whereas the tail harbors the WAVE1-interacting region proposed to link Myo16 to PI3K–WAVE–Arp2/3 actin nucleation pathway ^29,30,32^. We transiently transfected HEK293T cells to express the Myo16 constructs. The expected molecular weights of all constructs were confirmed by immunoblotting with an α-Myo16 antibody before proteomics experiments (Fig. S1A).

**Figure 1.**
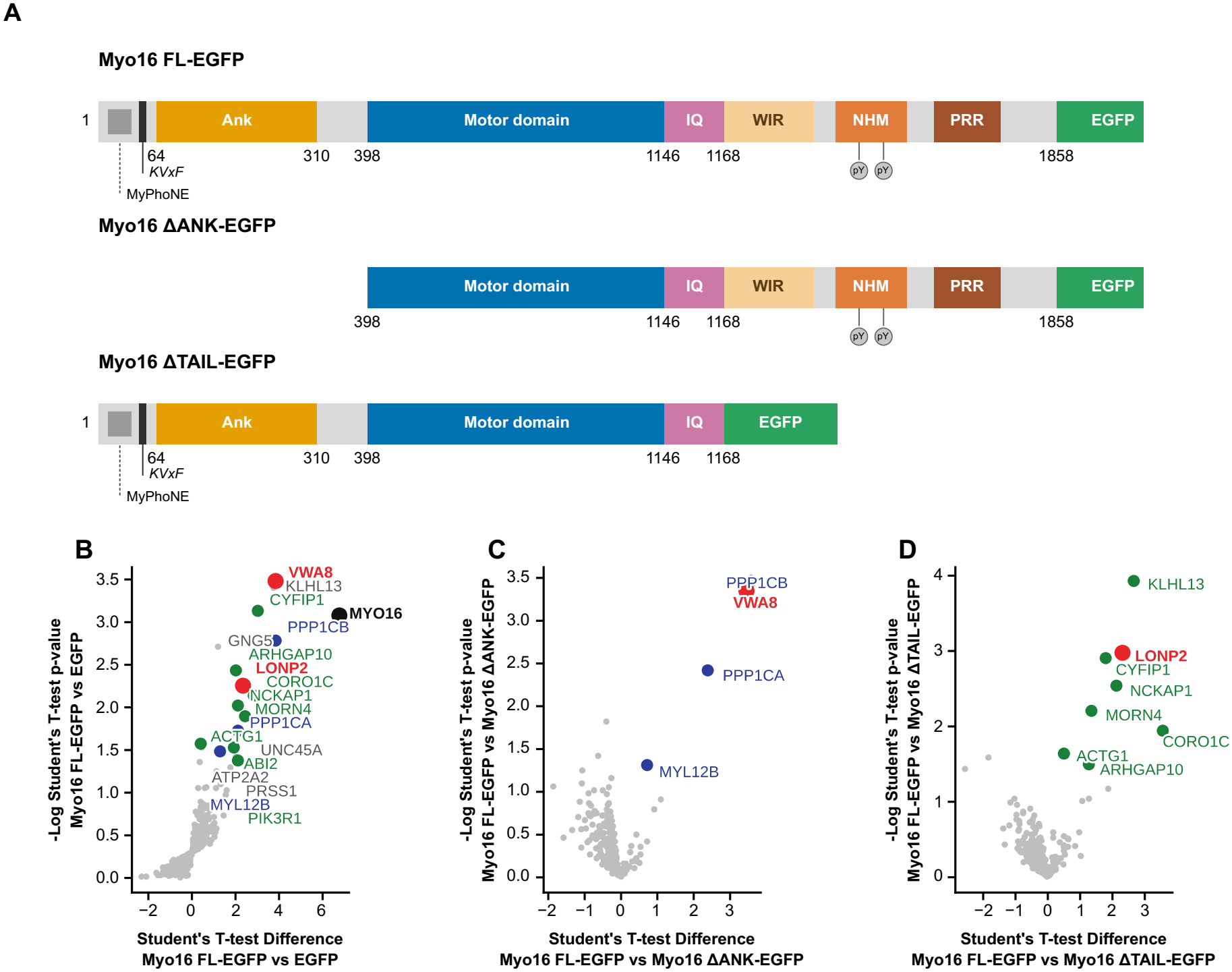
Protein association profiles of Myo16 constructs. **(A)** Schematic representation of the Myo16 constructs used in this study. Full-length Myo16 (FL, aa 1–1858), ankyrin-deleted Myo16 (ΔANK, aa 398–1858), and tail-deleted Myo16 (ΔTAIL, aa 1–1168) were expressed as C-terminally EGFP-tagged constructs. Residue numbering refers to human Myo16 (1858 aa). The domains indicated are the ankyrin-repeat domain (Ank, aa 64–310), the motor domain (aa 398– 1146), the IQ motif (aa 1146–1168), and the C-terminal domain (aa 1169–1858), which spans from the end of the IQ motif to the C-terminus. Within the C-terminal domain: WIR, WAVE-1 interacting region; NHM, non-helical motif; PRR, proline-rich region. Within the N-terminal region preceding the ankyrin repeats: KVxF, PP1-binding motif; MyPhoNE, Myosin Phosphatase N-terminal Element. Tyrosine phosphorylation sites within the NHM are shown as gray circles. Domains are drawn schematically and are not to scale. **(B–D)** Volcano plots showing proteins enriched in anti-GFP immunoprecipitation eluates, comparing Myo16FL-EGFP with the EGFP control **(B),** with Myo16ΔANK-EGFP **(C)**, and with Myo16ΔTAIL-EGFP **(D)**. The Student’s t-test difference is plotted on the x-axis against the −log₁₀ Student’s t-test p-value on the y-axis. Green points represent actin cytoskeleton remodeling proteins, blue points indicate phosphatase-related proteins, and red points highlight the organelle-associated proteins LonP2 and VWA8. The bait, Myo16, is shown in black **(B)**. Gray points represent proteins that were not selectively enriched.

We performed co-immunoprecipitation with α-GFP (Co-IP) of each Myo16-EGFP construct (Fig. 1A) using HEK293T lysates under native conditions, followed by LC-MS/MS analysis of the eluates. Comparison of Myo16FL-EGFP eluates with an EGFP-only control (Fig. 1B) identified significant enrichment of proteins in known Myo16-associated functional categories, including actin cytoskeleton remodeling factors, such as SCAR/WAVE regulatory complex components and filopodium-associated proteins, as well as protein phosphatase 1 catalytic and regulatory subunits, consistent with the known PP1C-binding activity of the ankyrin-repeat domain (Fig. 1B, highlighted in green and blue, respectively). In addition to these expected interactions, two organelle-associated AAA+ ATPase proteins were significantly enriched in Myo16FL-EGFP eluates relative to the EGFP control: the peroxisomal Lon protease 2 (LonP2) ^22,23^, which functions in peroxisomal matrix protein quality control, and Von Willebrand factor A domain-containing protein 8 (VWA8), a protein reported to localize to peroxisomes and to the matrix-facing side of the inner mitochondrial membrane ^38,39^. Gene Ontology Cellular Component enrichment analysis of proteins enriched with Myo16FL-EGFP confirmed overrepresentation of actin cytoskeletal and cell adhesion compartments, including the SCAR complex, filopodium tip, focal adhesion, and actin cytoskeleton terms (Fig. S2A, B).

To assign Myo16-associated proteins to specific structural domains, we compared Myo16FL-EGFP eluates with those from each deletion construct. In the Myo16FL-EGFP versus Myo16ΔANK-EGFP comparison, VWA8 was preferentially enriched with full-length Myo16, indicating that the ankyrin-repeat domain is required for efficient Myo16–VWA8 association (Fig. 1C). PP1 catalytic and regulatory subunits were also preferentially enriched with full-length Myo16 relative to Myo16ΔANK-EGFP, consistent with the established role of the ankyrin repeats in PP1c binding (Fig. S2C-D). In the complementary Myo16FL-EGFP versus Myo16ΔTail-EGFP comparison, LonP2 was significantly enriched with full-length Myo16, indicating that the C-terminal tail is required for efficient LonP2 association (Fig. 1D). Actin cytoskeleton remodeling proteins were also substantially enriched in this comparison, consistent with the known role of the Myo16 tail in WAVE1 complex recruitment (Fig. S2E-F). Together, these domain-resolved comparisons link VWA8 association to the ankyrin-repeat domain and LonP2 association to the tail domain, indicating that these organelle-associated AAA+ ATPases associate with distinct Myo16 structural regions. Additional lysate incubation altered the overall protein recovery profiles, particularly for Myo16ΔTail (Fig. S3A, B). Nevertheless, the characteristic domain-dependent recovery patterns of LonP2 and VWA8 were maintained across the different purification conditions (Fig. S3C).

To validate the Myo16–LonP2 association independently of overexpression and the GFP-trap, we performed reverse co-immunoprecipitation from untransfected SK-N-SH cells using an α-LonP2 antibody. We recovered endogenous Myo16 via LonP2 immunoprecipitation but not in the no-antibody control (Fig. S1B, N=2). Thus, endogenous Myo16 and LonP2 are associated in a neuronal cell line that endogenously expresses Myo16.

### Structural modeling identifies a potential LonP2-interacting region in the Myo16 tail

To test whether the domain-specific associations identified by proteomics reflect direct binding, we modeled them with AlphaFold 3 (AF3) via the AlphaFold Server ^40^. We evaluated the predictions using two complementary interface confidence scores, ipTM and ipSAE ^41^, and repeated the modeling with independent random seeds to assess reproducibility. Because high interface confidence does not establish binding, the predictions were interpreted as structural evidence supporting or questioning possible direct interactions (see Materials and Methods).

As a positive control, we modeled the Myo16 N-terminal region (residues 1– 397) with PP1cβ. AF3 consistently predicted a high-confidence complex in which the Myo16 KVHF motif (residues 55–58) occupied the conserved PP1-binding groove, while the N-terminal helix and ankyrin repeats formed additional contacts with PP1cβ (Fig. S8A-C). This agrees with the established MYPT1-PP1 interaction ^42^. Mutation of the PP1-binding motif reduced the predicted confidence but did not eliminate the interface, suggesting that additional contacts involving the ankyrin-repeat domain contribute to the interaction (Fig. S8A). In contrast, modeling different regions of Myo16 with VWA8, either alone or in the presence of PP1cβ, did not produce a confident interface (Fig. S8C). These findings suggest that the Myo16-VWA8 association detected by proteomics may be indirect or require additional molecular components.

Modeling the largely disordered Myo16 C-terminal tail with LonP2 initially produced low-confidence predictions. However, analysis of shorter tail fragments repeatedly identified a potential interaction involving Myo16 residues 1670-1688 and the LonP2 N-terminal domain (Fig. S9A-D). Although this interface was reproduced across independent predictions, its confidence remained limited (ipTM 0.53–0.58; ipSAE 0.27–0.37). Notably, replacing four hydrophobic residues within this Myo16 region with alanine substantially reduced the predicted interface confidence (Fig. S9A). In addition, no comparable interaction was predicted with the corresponding domain of the mitochondrial LonP2 paralog, LonP1 (Fig. S9A). These computational controls suggest that the proposed interface depends on specific features of the Myo16 sequence and the LonP2 N-terminal domain. Together, these results identify a potential interaction region in the Myo16 C-terminal tail that may contribute to its association with LonP2. However, the limited confidence of the predicted interface does not establish direct binding.

### Subpopulation of endogenous Myo16 colocalizes with peroxisomal markers in neuronal and hepatic cell lines

The identification of peroxisome-associated proteins in the Myo16 interactome prompted us to investigate whether Myo16 colocalizes with peroxisomal markers in cells. We performed dual-channel immunofluorescence in two human cell lines that represent the biological contexts in which Myo16 and peroxisomes are relevant: SK-N-SH human neuroblastoma cells, which reflect Myo16’s high neural expression, and HepG2 human hepatocellular carcinoma cells, which contain abundant peroxisomes due to their hepatic origin and role in lipid metabolism. We detected endogenous Myo16 using an affinity-purified polyclonal antibody raised against the motor domain, which showed immunoreactivity in both cell lines, consistent with previously reported Myo16 localization patterns ^29,33,34^. Peroxisomes were labeled with an antibody against PMP70, an abundant 70 kDa peroxisomal membrane protein that produces a characteristic cytoplasmic punctate pattern and is a well-established marker for this organelle ^43^.

In both SK-N-SH and HepG2 cells, PMP70 labeled discrete cytoplasmic puncta with no detectable nuclear signal, consistent with the exclusively cytoplasmic localization of peroxisomes (Figs. 2, S4). Endogenous Myo16 appeared as a punctate signal distributed throughout the nucleus, perinuclear region, and cytoplasm. In SK-N-SH cells, the Myo16 signal was prominent throughout the cell body, including the cytoplasm, whereas in HepG2 cells, Myo16 was more concentrated in the nucleus and perinuclear region (Fig. 2B). Examination of individual z-sections and maximum-intensity projections revealed that subsets of Myo16 puncta were spatially coincident with PMP70-positive structures, particularly in the perinuclear region. PMP70-positive puncta were particularly abundant in the perinuclear region of HepG2 cells, consistent with the high peroxisome content of hepatic cells (Fig. 2A).

**Figure 2.**
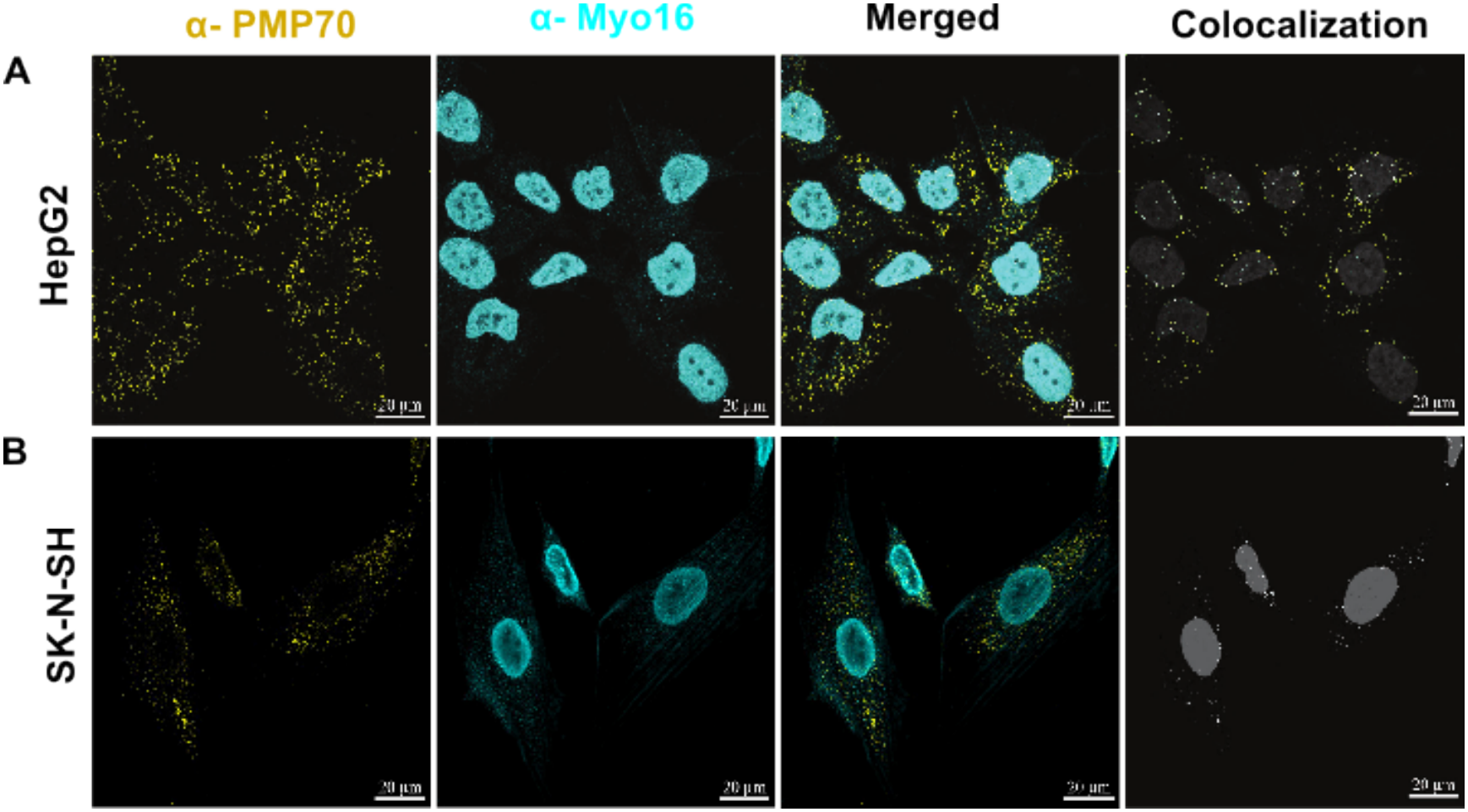
Myo16 partially colocalizes with peroxisomes in HepG2 and SK-N-SH cells. HepG2 **(A)** and SK-N-SH **(B)** cells were fixed, permeabilized, and co-immunostained with antibodies against the peroxisomal membrane protein PMP70/ABCD3 (α-PMP70, pseudocolored yellow; first column) and Myo16 (α-Myo16, pseudocolored turquoise; second column). The third column shows the merged channels, and the fourth column shows the colocalization map, which displays only pixels positive in both channels [white/bright] over a grayscale outline of the nucleus. Images are z-stacks of optical sections ∼1 µm thick, acquired at 0.5 µm intervals (Zeiss LSM 710, Plan-Apochromat 63×/1.4 oil). Scale bars, 20 µm. Colocalization was quantified using the Pearson correlation coefficient (PCC), Manders overlap coefficient (MOC), and Manders colocalization coefficients (MCC) in ZEISS ZEN Blue software (version 3.6), yielding PCC/MOC values of -0.09 ± 0.02/0.67 ± 0.01 for HepG2 and -0.04 ± 0.02/0.73 ± 0.01 for SK-N-SH cells.

To quantify Myo16 and PMP70 colocalization, we analyzed confocal Z-stacks using the ZEN software colocalization module with stringent, channel-specific intensity thresholds. The Myo16 threshold excluded background and very low-intensity cytoplasmic signal, while the PMP70 threshold eliminated nuclear bleed-through. Colocalization masks from the analyzed images showed overlapping pixels between Myo16 and PMP70 across the cell body in both cell lines (Fig. 3). In SK-N-SH cells, overlap occurred throughout the perinuclear region and cytoplasm, whereas in HepG2 cells, it was more concentrated in the perinuclear zone.

**Figure 3.**
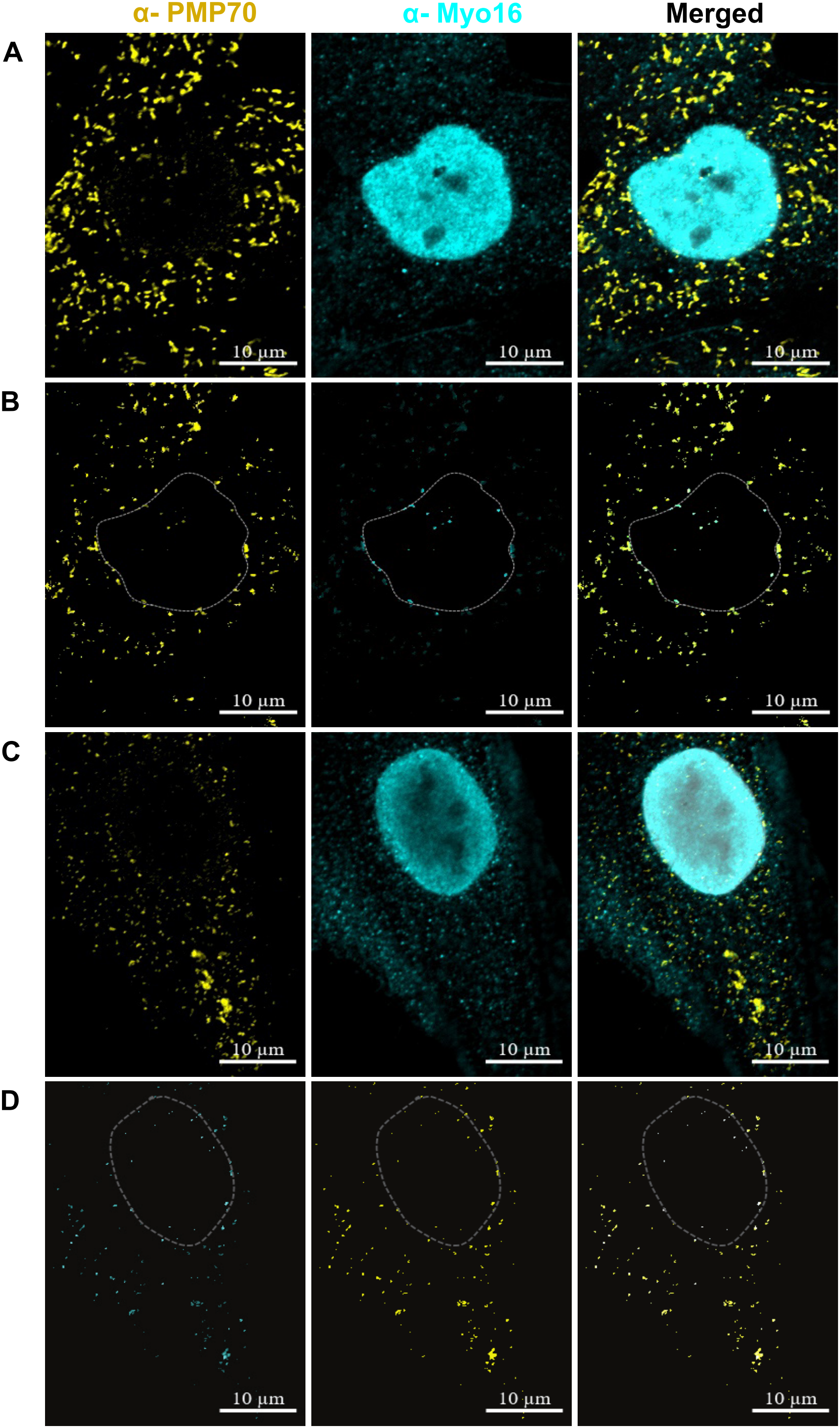
Endogenous Myo16 colocalizes with PMP70 in the perinuclear region and cytoplasm of HepG2 and SK-N-SH cells. Magnified regions of the cells shown in Figure 2 were analyzed using the colocalization module in ZEN with stringent, channel-specific intensity thresholds determined manually from single-stained controls and background regions. Colocalized pixels are those exceeding the threshold in both the Myo16 and PMP70 channels. In each row, the columns show, from left to right, PMP70 immunostaining (α-PMP70, pseudocolored yellow), Myo16 immunostaining (α-Myo16, pseudocolored turquoise), and the merged image. **(A)** Magnified region of a HepG2 cell. **(B)** The corresponding colocalization mask, in which only above-threshold pixels are retained; overlapping Myo16 and PMP70 signals are concentrated in the perinuclear region and are sparser in the peripheral cytoplasm. **(C)** Magnified region of an SK-N-SH cell. **(D)** The corresponding colocalization mask, in which overlapping signals are distributed throughout the perinuclear region and the cytoplasm. In **(B)** and **(D)**, the nuclear border is outlined (dotted line) based on Hoechst staining, which is not displayed, to indicate the position of the colocalized signal relative to the nucleus. Scale bars, 10 µm.

To assess whether Myo16 and PMP70 signals co-vary locally along discrete cellular trajectories, we generated fluorescence intensity-distance line plots using the ZEN profile tool across representative regions of interest marked with white arrows in each image (Figs. 4, 5). The resulting profiles showed local co-occurrence of Myo16 and PMP70 intensity peaks in both cell lines, consistent with local spatial overlap. Because Myo16 and PMP70 have distinct cellular distributions, their signals did not fully co-vary across the entire cell: PMP70-rich cytoplasmic regions often contained less Myo16, while Myo16-rich nuclear regions contained less PMP70.

**Figure 4.**
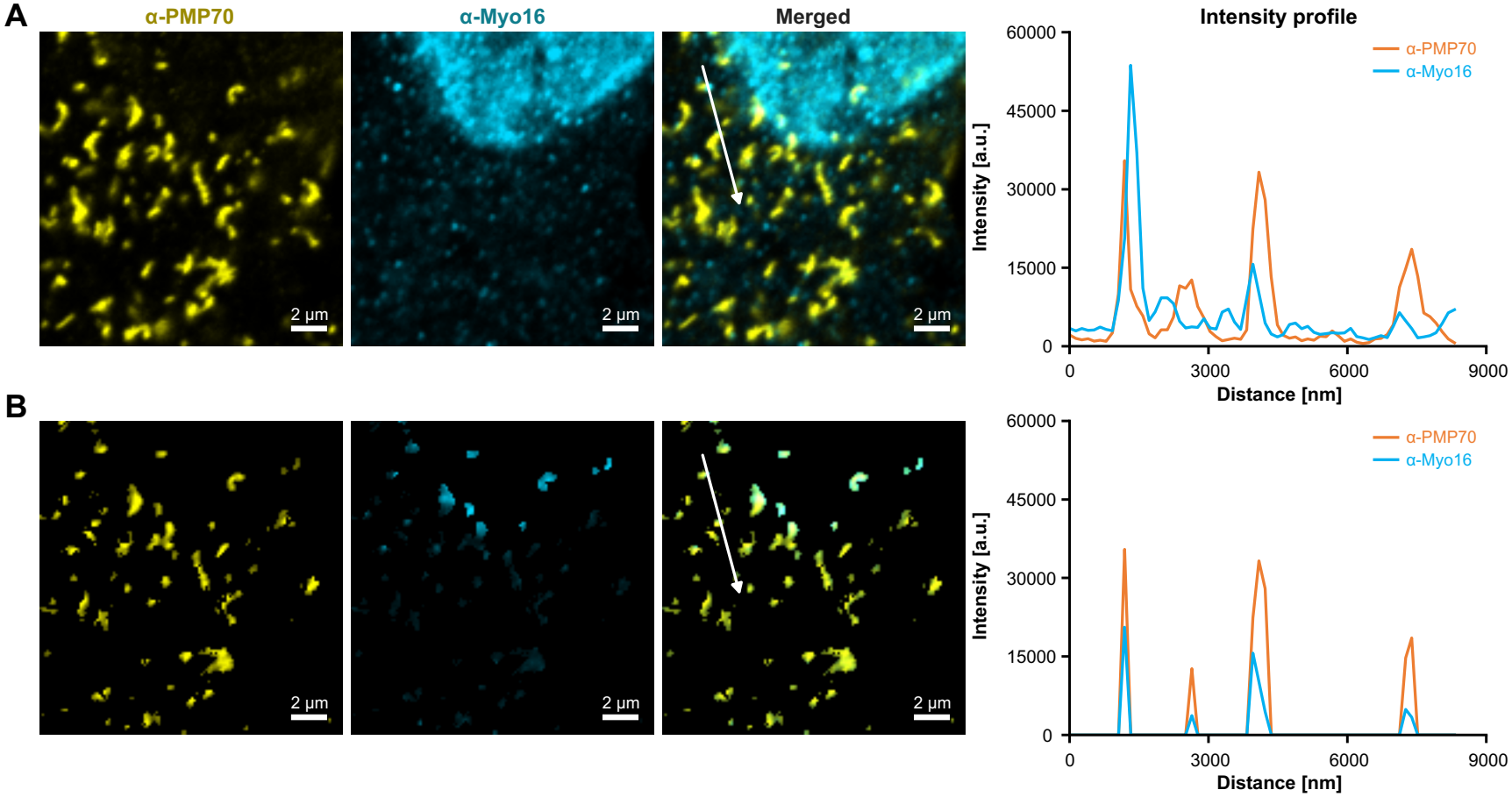
Line-scan intensity profiles confirm local overlap between endogenous Myo16 and PMP70 in HepG2 cells. A digitally magnified region of interest adjacent to the nucleus of a HepG2 cell (from the cell shown in Figure 2), co-immunostained for PMP70 (α-PMP70, pseudocolored yellow) and Myo16 (α-Myo16, pseudocolored turquoise). Fluorescence intensity in both channels was measured along the line indicated by the white arrow in the merged image, with distance increasing from the tail to the head of the arrow. Each row shows, from left to right, α-PMP70, α-Myo16, the merged image, and the corresponding intensity–distance profile. **(A)** The region before processing. The profile (global conditions) shows the raw local signal distribution, including background and noise from both channels. **(B)** The same region after applying channel-specific intensity thresholds (as described for Figure 3), retaining only colocalized pixels, that is, pixels above threshold in both channels. In the thresholded profile (stringent conditions), each residual PMP70 peak coincides with a Myo16 peak along the line, indicating local overlap of the Myo16 and PMP70 signals. In this thresholded profile, the Myo16 peaks are lower in amplitude than the PMP70 peaks, indicating positional overlap rather than comparable signal intensity. In both plots, the blue trace represents Myo16 and the orange trace PMP70; intensity is expressed in arbitrary units (gray values) and distance in nm. Profiles are from a single representative line scan; Table S1 represents the PCC/MOC/MCC coefficient analysis (n=10 Fields of View (FOVs)). Scale bars: 2 µm.

**Figure 5.**
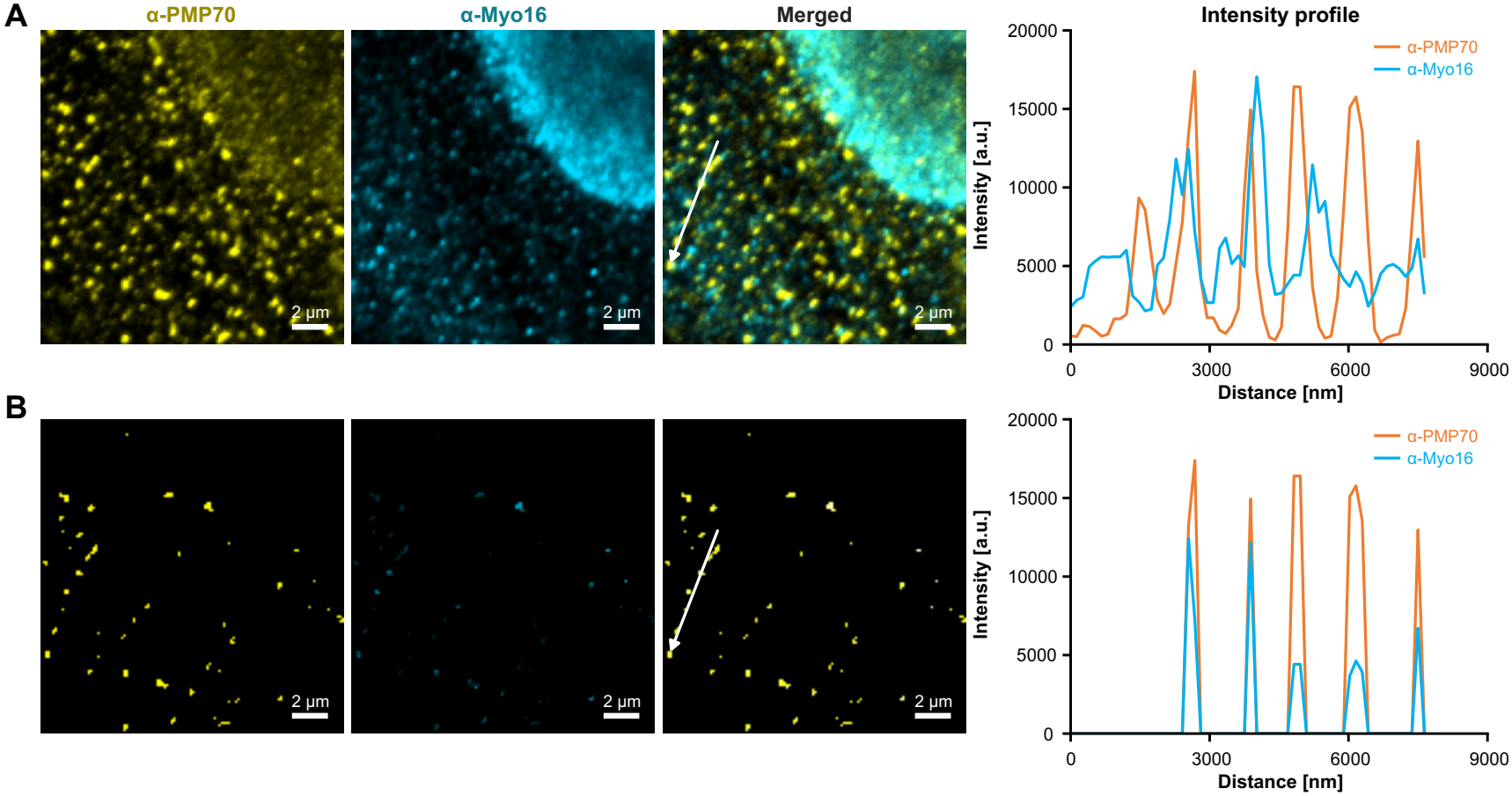
Line-scan intensity profiles confirm local overlap between endogenous Myo16 and PMP70 in SK-N-SH cells. A digitally magnified region of interest adjacent to the nucleus of an SK-N-SH cell (from the cell shown in Figure 2), co-immunostained for PMP70 (α-PMP70, pseudocolored yellow) and Myo16 (α-Myo16, pseudocolored turquoise). Fluorescence intensity in both channels was measured along the line indicated by the white arrow in the merged image, with distance increasing from the tail to the head of the arrow. Each row shows, from left to right, α-PMP70, α-Myo16, the merged image, and the corresponding intensity–distance profile. **(A)** The region before processing. The profile (global conditions) shows the raw local signal distribution, including background and noise from both channels. In SK-N-SH cells, the Myo16 signal is prominent in the nucleus and cytoplasm, raising the Myo16 baseline along the line. **(B)** The same region after applying channel-specific intensity thresholds (as described for Figure 3), retaining only colocalized pixels. In the thresholder profile (stringent conditions), each residual PMP70 peak coincides with a Myo16 peak along the line, indicating local overlap of the Myo16 and PMP70 signals. As in HepG2 cells (Figure 4), the Myo16 peaks are lower than or comparable to the PMP70 peaks, indicating positional overlap rather than comparable signal intensity. In both plots, the blue trace represents Myo16 and the orange trace PMP70; intensity is expressed in arbitrary units (gray values) and distance in nm. Profiles are from a single representative line scan; Table S1 represents the PCC/MOC/MCC coefficient analysis (n= 9 Fields of View (FOVs) ). Scale bars: 2 µm.

We next quantified Myo16–PMP70 colocalization in multiple cells using three complementary parameters: Pearson correlation coefficient (PCC), Manders overlap coefficient (MOC), and Manders colocalization coefficients (MCC). The low PCC values indicated weak overall intensity correlation between the two proteins, consistent with their different cellular distributions. In contrast, Manders-based analysis revealed partial and asymmetric overlap. Approximately 44% and 51% of the PMP70 signal overlapped with Myo16-positive regions in HepG2 and SK-N-SH cells, respectively, whereas only a small fraction of the total Myo16 signal overlapped with PMP70 (Table S1). These findings are consistent with partial spatial association between Myo16 and PMP70-positive peroxisomal regions rather than extensive colocalization of the two proteins.

### Myo16 shows limited colocalization with Tom20-positive mitochondrial regions

Because VWA8 has been reported to localize to both peroxisomal and mitochondrial compartments, we asked whether Myo16 also shows spatial proximity to mitochondria. We performed dual-channel immunofluorescence for endogenous Myo16 and the outer mitochondrial membrane marker Tom20 in SK-N-SH and HepG2 cells.

Confocal z-stack imaging revealed that Tom20 displayed the expected ovoid, rod-like, and tubular morphology of the mitochondrial network in both cell lines (Fig. 6). In SK-N-SH cells, the mitochondrial network was distributed broadly throughout the cytoplasm and perinuclear zone, whereas in HepG2 cells it was more compact and concentrated in the perinuclear region. The Myo16 signal exhibited the same nuclear, perinuclear, and cytoplasmic punctate pattern described above. Under conservative threshold settings, applied to minimize the impact of elevated Tom20 background, Myo16 and Tom20 showed partial spatial overlap mostly in the perinuclear regions in both cell lines. In SK-N-SH cells, overlapping pixels were present across the broader mitochondrial network, whereas in HepG2 cells, the overlap was mainly perinuclear. Under the specified intensity thresholds, quantitative colocalization analysis of Tom20 and Myo16 in HepG2 revealed low PCC (−0.12 ± 0.03, Table S1) but higher MOC (0.78 ± 0.02, Table S1), with MCC values indicating limited Myo16 overlap with Tom20-positive regions (MCC_Myo16(Tom20)_ 0.05 ± 0.01) and partial overlap of Tom20 with Myo16-positive regions (MCC_Tom20(M16)_ 0.26 ± 0.06, Table S1). Collectively, these data suggest that Myo16–Tom20 colocalization is weaker and more spatially restricted than Myo16–PMP70 colocalization and should be interpreted cautiously given Tom20 background.

**Figure 6.**
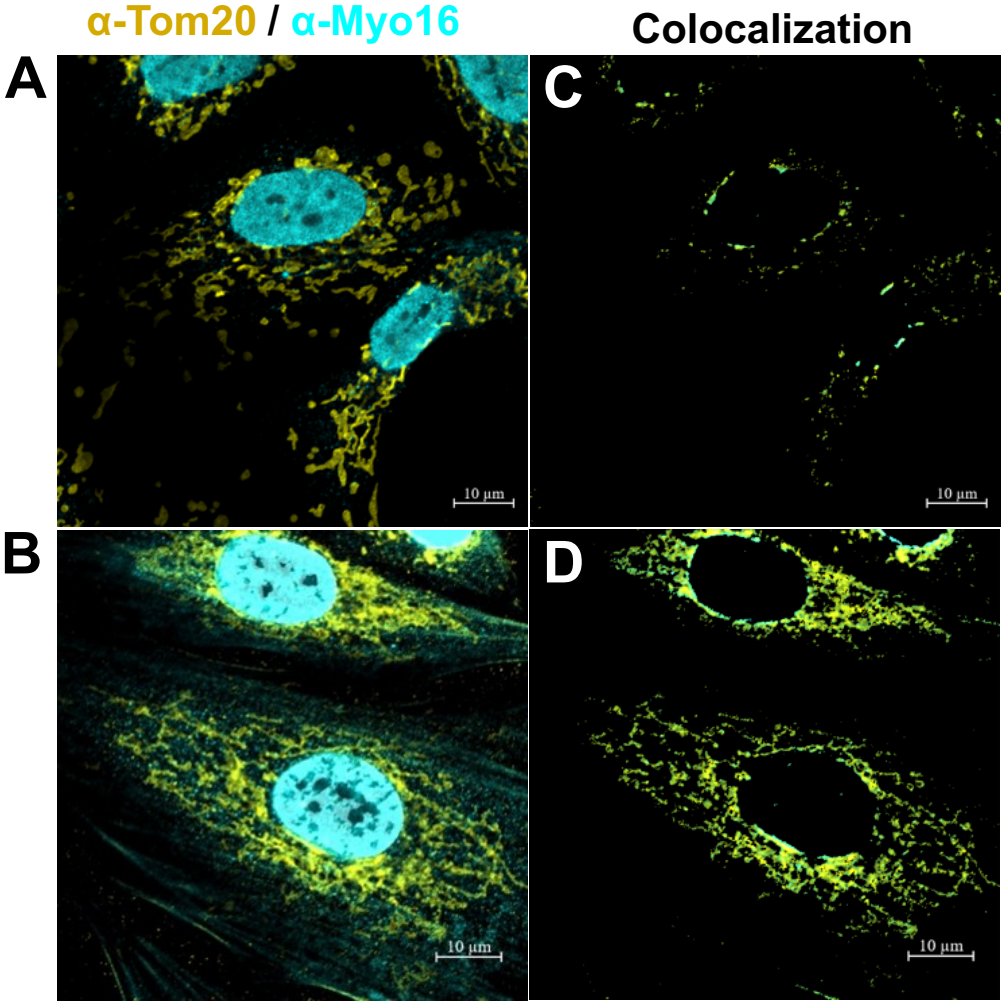
Myo16 shows limited overlap with Tom20-positive mitochondrial regions in HepG2 and SK-N-SH cells. Endogenous Myo16 (α-Myo16, pseudocolored turquoise) and the outer mitochondrial membrane protein Tom20 (α-Tom20, pseudocolored yellow) were co-immunostained in HepG2 **(A, C)** and SK-N-SH **(B, D)** cells. **(A, B)** Merged images showing the global staining of both channels. **(C, D)** Colocalization masks of the same fields, generated with the ZEN colocalization module using channel-specific intensity thresholds (as described for Figure 3). Only colocalized pixels, that is, pixels above threshold in both the Myo16 and Tom20 channels, are shown. **(C)** In HepG2 cells, Myo16–Tom20 overlap is sparse and restricted, observed mainly in the perinuclear region. **(D)** In SK-N-SH cells, overlap is partial and extends across the perinuclear and cytoplasmic mitochondrial network. Scale bars: 10 µm.

To confirm the validity of the colocalization methodology and to establish a benchmark for a bona fide motor–organelle association, we used Myo19 as a positive control. Myo19 is a class XIX myosin anchored to the outer mitochondrial membrane that drives mitochondrial motility along actin filaments ^5–7^. We performed dual immunofluorescence for endogenous Myo19 and Tom20 in SK-N-SH and HepG2 cells under conditions identical to those used for the Myo16 experiments. Quantitative colocalization analysis, performed with threshold conditions analogous to those used for the Myo16 experiments, showed extensive spatial overlap of Myo19 and Tom20 in both cell lines, consistent with Myo19 being an integral component of the mitochondrial surface. PCC mean values were 0.15 ± 0.02 in HepG2 cells and 0.24 ± 0.05 in SK-N-SH cells, whereas MOC mean values were 0.92 ± 0.003 and 0.92 ± 0.004, respectively. MCC Myo19 mean values were 0.68 ± 0.02 and 0.56 ± 0.09, while MCC_Tom20(M19)_ mean values were 0.31 ± 0.03 and 0.60 ± 0.04, respectively (Table S1).

### Tail-deleted Myo16 induces perinuclear clustering of peroxisomal markers

Our proteomics data linked the Myo16 C-terminal tail to LonP2 association and actin-remodeling functions, raising the possibility that this domain contributes to intracellular peroxisome distribution. Consistent with this possibility, our immunofluorescence data showed spatial colocalization of Myo16 and peroxisomes. We therefore investigated the phenotypic consequences of disrupting Myo16 domain architecture on peroxisomal marker distribution. U2OS osteosarcoma cells were transiently transfected with three EGFP-tagged Myo16 constructs and stained with an antibody against Pex14, a core component of the peroxisomal import machinery and a robust marker of the peroxisomal membrane. We selected U2OS cells for their large, flat cytoplasmic area, which facilitates tracking individual peroxisomal structures by confocal microscopy, and for their relative ease of transfection.

Confocal z-stack imaging of transfected U2OS cells revealed domain-dependent differences in the distribution of both Myo16 and peroxisomes (Fig. 7, Fig. S5). In cells overexpressing Myo16FL-EGFP, the construct localized to the nucleus and perinuclear region, with an additional cytoplasmic component, and Pex14-positive structures remained distributed across the perinuclear zone and cytoplasm. A similar pattern was observed in Myo16ΔANK-EGFP-expressing cells: after deleting the Myo16 ankyrin domain, it distributed predominantly in the perinuclear region and cytoplasm, with reduced nuclear accumulation compared with the full-length construct, and Pex14-labeled peroxisomes remained dispersed across the perinuclear and cytoplasmic compartments. In marked contrast, in cells overexpressing Myo16ΔTail-EGFP, it was predominantly observed in the perinuclear region. Pex14 signals concentrated into highly intense, discrete puncta in the perinuclear region, with greatly reduced cytoplasmic dispersal of Pex14-positive structures. Thus, perinuclear clustering of the peroxisomal marker was specifically associated with expression of the tail-deleted construct and was not observed with overexpression of full-length or ankyrin-deleted Myo16. Aggregation is less likely, since all EGFP-tagged Myo16 constructs functioned fully during enrichment to identify protein-binding partners using column chromatography, which was performed before MS/MS.

**Figure 7.**
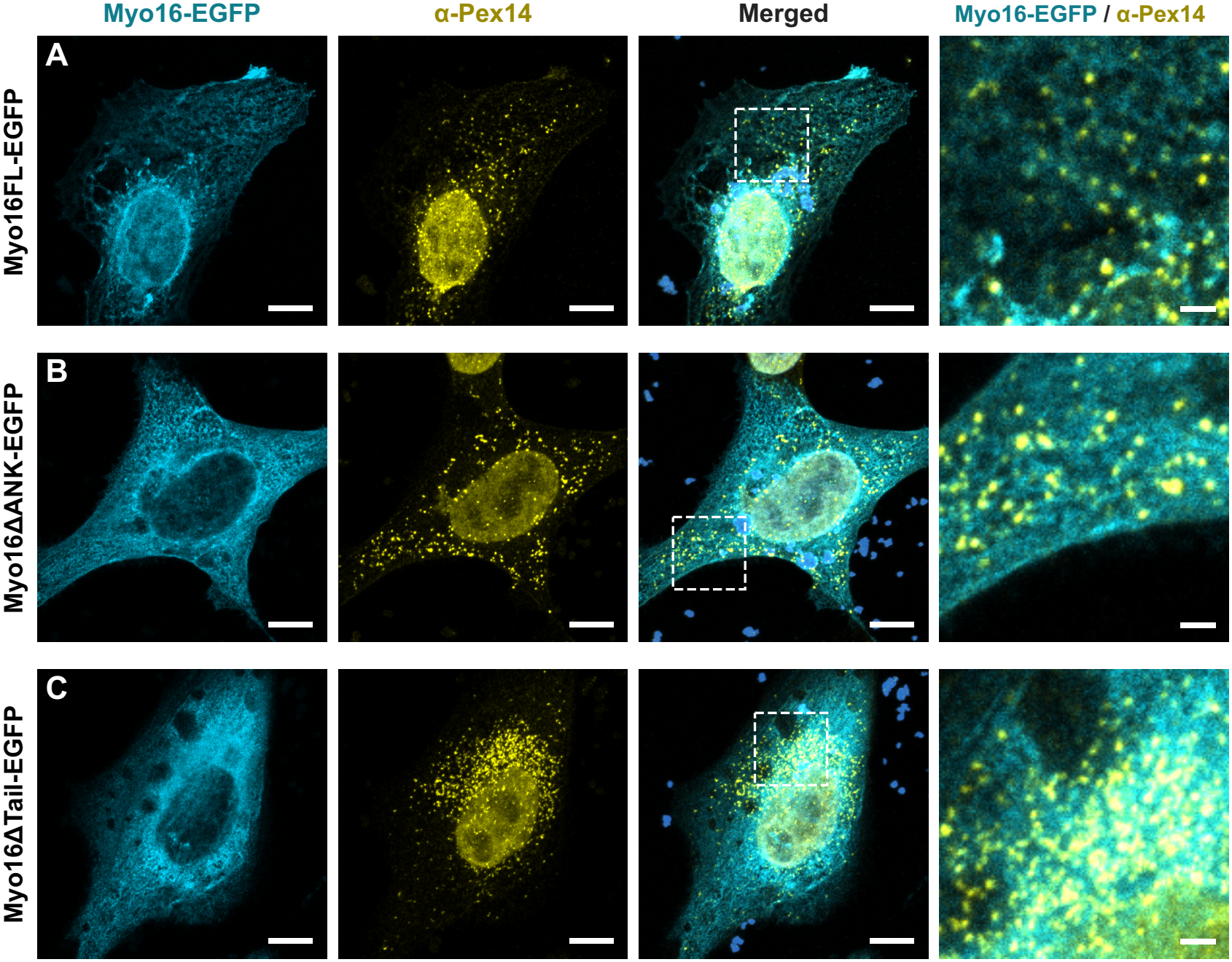
Tail-deleted Myo16 induces perinuclear clustering of Pex14-positive peroxisomes in U2OS cells. U2OS cells were transfected with **(A)** Myo16FL-EGFP, **(B)** Myo16ΔANK-EGFP, or **(C)** Myo16ΔTail-EGFP, fixed 48 h after transfection, and immunostained for the peroxisomal membrane protein Pex14 (α-Pex14). Nuclei were counterstained with Hoechst-33258. Each row shows, from left to right, Myo16-EGFP (turquoise), Pex14 (yellow), the merged image (Myo16-EGFP, turquoise; Pex14, yellow; Hoechst-33258, blue), and a magnified view of the boxed region showing Myo16-EGFP with Pex14. In cells expressing **(A)** Myo16FL-EGFP and **(B)** Myo16ΔANK-EGFP, Pex14-positive peroxisomes are distributed throughout the perinuclear region and cytoplasm, interspersed with the Myo16-EGFP signal. **(C)** In cells expressing Myo16ΔTail-EGFP, Pex14-positive peroxisomes concentrate in dense perinuclear clusters, with much less cytoplasmic distribution. Images are maximum-intensity projections of confocal z-stacks acquired with identical settings. Scale bars: 10 µm (main panels), 2 µm (magnified views).

Colocalization analysis further illustrated the domain-dependent spatial relationship between Myo16 domain deletions and Pex14 (Fig. 7, Fig. S5). Under Myo16FL-EGFP and Myo16ΔANK-EGFP expression, Myo16–Pex14 overlapping pixels were distributed throughout the perinuclear region and cytoplasm, with somewhat stronger overlap near the nucleus. Under Myo16ΔTail-EGFP overexpression, overlapping pixels were concentrated almost exclusively in the perinuclear zone and corresponded to tightly clustered punctate structures visible in the individual channels. Distance plots from representative regions of interest showed comparable peak profiles for Myo16-EGFP and Pex14 across all three transfection conditions. Notably, Myo16 peak intensities in the perinuclear region were disproportionately elevated in the Myo16ΔTail-EGFP condition relative to cytoplasmic regions.

To test whether this phenotype depended on the EGFP tag or on the use of Pex14 as the peroxisomal marker, we repeated the domain-deletion experiments using HaloTag-conjugated Myo16 constructs (Myo16FL-Halo, Myo16ΔANK-Halo, and Myo16ΔTail-Halo), labeled with a tetramethylrhodamine (TMR) HaloTag ligand, and co-transfected them in U2OS cells with Pex26-EGFP as an orthogonal peroxisomal marker. Pex26 is a tail-anchored peroxisomal membrane peroxin distinct from Pex14, providing an additional label for the same organelle. We included single- and double-transfection conditions to confirm that Pex26-EGFP co-expression did not perturb Myo16 construct expression; we verified this by immunoblotting with α-Myo16, α-HaloTag, and α-Pex14 antibodies (Fig. S6). Interestingly, transfection of U2OS cells with any Myo16 construct altered the apparent Pex14 immunoreactive band, suggesting a possible effect on Pex14 post-translational modification ^44^. This observation requires further validation.

Confocal imaging of the HaloTag series (Fig. S7) reproduced the core findings of the EGFP experiments. Myo16FL-Halo and Myo16ΔANK-Halo produced diffuse perinuclear and cytoplasmic Pex26-EGFP signals comparable to those in cells expressing Pex26-EGFP alone. In cells overexpressing Myo16ΔTail-Halo, both Myo16 and the Pex26-EGFP signals became highly concentrated in dense perinuclear puncta, recapitulating the peroxisome-clustering phenotype observed with the EGFP-tagged ΔTail construct and Pex14. Colocalization masks confirmed that colocalized pixels under Myo16ΔTail-Halo overexpression were restricted to perinuclear puncta, whereas both other constructs produced overlap extending into the cytoplasm. Intensity–distance profiles showed comparable peak profiles for the Myo16-Halo and Pex26-EGFP channels across all three constructs, with the most prominent perinuclear intensity enrichment again observed under Myo16ΔTail-Halo overexpression. Together, experiments using two independent tagging strategies and two peroxisomal markers (Pex14 and Pex26) showed reproducible perinuclear redistribution of peroxisomal markers following expression of tail-deleted Myo16. These findings suggest that the Myo16 C-terminal tail contributes to normal peroxisomal organization.

Tail-deleted Myo16 still overlapped with Pex14- and Pex26-positive perinuclear puncta, suggesting that regions outside the tail may also contribute to its association with peroxisomes. Because Myo16 also colocalized with PMP70 and Pex14 in neuronal and hepatic cells, we modeled these pairs with the Myo16 N-terminal region. AF3 did not predict a confident interface with PMP70 (full-length or its cytosolic domain, residues 383–659) or with Pex14 (Fig. S10A). In 17 of 20 low-confidence Pex14 models, its proline-rich segment (residues 228–242) lay in the Myo16 ankyrin groove (Fig. S10B, C), but the predicted aligned error gave little support for this contact (Fig. S10D). These associations are therefore likely indirect.

## Discussion

Here, we show that Myo16, a vertebrate-specific unconventional myosin whose cytoplasmic functions remain incompletely defined, is linked to intracellular peroxisome distribution. Using domain-resolved co-immunoprecipitation coupled with MS, we identified two previously unrecognized Myo16-associated AAA+ ATPases: the peroxisomal Lon protease LonP2, which associates with the C-terminal tail, and the dual peroxisomal/mitochondrial AAA+ ATPase VWA8, which associates with the N-terminal ankyrin-repeat domain. We further found that endogenous Myo16 puncta partially colocalize with peroxisomal markers, and that tail-deleted Myo16 reproducibly reallocates those markers to the perinuclear region.

Our LC-MS/MS also identified known Myo16 interactors, including components of the SCAR/WAVE regulatory complex (WRC), the PI3K regulatory subunit p85, and filopodial actin-remodeling proteins. This recapitulates the signaling module originally described by Yokoyama and colleagues ^32^ and later confirmed biophysically and in cells (Telek et al., 2021). In addition, PP1 catalytic and regulatory subunits were preferentially enriched with full-length Myo16 compared with Myo16ΔANK, consistent with the established role of the ankyrin-repeat domain in PP1c association ^30^. Recovering these established interactions provides important internal validation of the LC-MS/MS dataset.

LonP2 and VWA8 are linked to organellar proteostasis and oxidative stress ^22,23,39,45^. LonP2 is an ATP-dependent serine protease and chaperone that regulates peroxisomal matrix protein quality control by degrading oxidatively damaged or misfolded substrates. It is upregulated in response to elevated reactive oxygen species (ROS). VWA8 is a structurally distinct AAA+ ATPase and has been reported at the peroxisome-mitochondria interface ^38,39^. VWA8 depletion in hepatocytes increases oxidative stress and triggers a broad compensatory response that remodels the mitochondrial electron transport chain. These findings raise the possibility that Myo16 is associated with proteins involved in organellar protein homeostasis, in addition to its established functions in WAVE/PI3K-dependent actin remodeling. The associations may be indirect, may involve import or organelle-remodeling intermediates, or may arise from partial peroxisome or mitochondrion disruption during lysis. We therefore termed them Myo16-associated organellar proteins rather than cytosolic adaptors, and future biochemical characterization is needed to test directness and map interaction modes.

The domain-resolved results indicate that VWA8 requires the ankyrin-repeat domain and that LonP2 requires the C-terminal tail, supporting the view that Myo16 is a multidomain scaffold. The Myo16b tail is an established multivalent, intrinsically disordered scaffold that harbors the WAVE1-interacting region, recruits PI3K p85 upon Fyn-mediated tyrosine phosphorylation, and backfolds onto the ankyrin domain in a molten-globule-like conformation that may control Myo16 autoinhibition and subcellular targeting (Yokoyama et al., 2011; Telek et al., 2021). Our tail-dependent enrichment of actin-remodeling proteins (Fig. 1D/S2E, F) aligns with this function.

LonP2 maps to the same region, raising the possibility that peroxisome-associated quality-control machinery and Myo16-dependent actin regulation are functionally linked. VWA8 expands the ankyrin-domain interactome beyond PP1cα and PP1cδ, which bind this domain and modulate phosphatase activity toward the myosin regulatory light chain (Kengyel et al., 2015).

Structural modeling provided additional insight into the possible nature of these associations. AF3 reproduced the established Myo16-PP1 interaction and identified a potential interface between a short region of the Myo16 C-terminal tail and the LonP2 N-terminal domain. Although the predicted LonP2 interface was reproduced across independent models and was sensitive to sequence substitutions, its confidence remained limited. In contrast, AF3 did not identify a confident interface between Myo16 and VWA8, suggesting that this association may be indirect or depend on additional components. These findings provide possible structural explanations for the proteomics results but do not establish direct binding or define the mechanism linking Myo16 to peroxisomal organization.

An important unresolved question is how Myo16, a predominantly cytosolic and nuclear protein, associates with LonP2, which resides in the peroxisomal matrix. One possibility is that the interaction occurs before LonP2 import, when the newly synthesized protein is accessible in the cytoplasm. Alternatively, the association may be indirect or mediated by larger protein complexes. Although the AF3 models identify a possible interaction region, they do not establish when or where this association occurs. Resolving this question will be important for understanding the relationship between Myo16 and peroxisomal organization.

Our imaging shows partial spatial overlap between endogenous Myo16 puncta and peroxisomal markers in two biologically distinct human cell lines. The low PCC values indicate a weak linear correlation between Myo16 and PMP70, and they do not co-distribute globally, as expected given the strong nuclear/perinuclear Myo16 pool and PMP70’s cytoplasmic localization. Manders-based measurements, by contrast, show measurable overlap between PMP70-positive signal and Myo16-positive structures, consistent with a spatial association with a subset of peroxisomes rather than direct molecular contact or stable residence on the peroxisomal membrane.

In yeast and plants, class V/XI myosins drive peroxisome motility along actin filaments via Inp2/Pex19-family adaptors ^13,15^. In mammalian cells, kinesin and dynein drive long-range directional transport along microtubules, with Pex14 serving as the principal microtubule-coupling factor ^24^. These mechanisms do not rule out an actin-based component for short-range positioning, tethering, or remodeling tied to quality control: RhoA, non-muscle myosin IIA, and ROCK II associate with peroxisomes; activated RhoA decouples peroxisomes from microtubules and promotes their actin-based anchorage ^26^ and Miro1 has been implicated in peroxisome motility ^25,46^. We therefore propose Myo16 as a vertebrate-specific actin-linked module that contributes to intracellular peroxisome distribution. Determining whether it is processive enough to drive net motility or functions as a dynamic tether to actin-rich cortical or perinuclear domains will require biochemical characterization of purified, active Myo16, an *in vitro* gliding assay, and single-molecule analysis.

In summary, we identify Myo16 as a previously unrecognized candidate regulator of peroxisome distribution. Domain-resolved proteomics and endogenous co-immunoprecipitation link Myo16 to peroxisome-associated proteins, and expression of tail-deleted Myo16 causes reproducible perinuclear redistribution of peroxisomal markers. Together, these observations suggest that Myo16 contributes to peroxisomal organization through a tail-dependent mechanism, potentially involving its established actin-remodeling functions. Further studies are needed to establish the molecular basis of these associations and to determine the role of endogenous Myo16 in peroxisome positioning.

## Materials and Methods

### Plasmids

Full-length Myo16 (Myo16FL), Myo16 lacking the N-terminal ankyrin-repeat domain (Myo16ΔANK), and Myo16 lacking the C-terminal tail (Myo16ΔTail) were each cloned into the pEGFP-N1 vector (Clontech #6085-1) to generate C-terminally EGFP-tagged constructs (Myo16FL-EGFP, Myo16ΔANK-EGFP, Myo16ΔTail-EGFP), and into the pFC14K HaloTag CMV Flexi Vector (Promega #G966A) to generate HaloTag-conjugated constructs (Myo16FL-Halo, Myo16ΔANK-Halo, Myo16ΔTail-Halo). pLJC5-3XHA-EGFP-Pex26 was purchased (Addgene #139054).

### Cell culture

U2OS (ATCC HTB-96™), HEK293T (ATCC CRL-3216), and HepG2 (ATCC HB-8065) cells were maintained in Dulbecco’s modified Eagle’s medium–high glucose (DMEM; Sigma-Aldrich, D5796) supplemented with 10% fetal bovine serum (FBS; Biowest, EU-s1400), 1% Antibiotic-Antimycotic 100× solution (Penicillin/Streptomycin/Amphotericin B; Biowest, L0010), and 4 mM L-glutamine (Biowest, X0550). SK-N-SH (ATCC HTB-11) cells were maintained in Minimum Essential Medium with Earle’s salts (Biowest, L0440) supplemented with 10% FBS, 1% Antibiotic-Antimycotic solution, 2 mM L-glutamine, and 1 mM sodium pyruvate (Sartorius, 03-042-1B). All cell lines were cultured at 37°C in a humidified atmosphere with 5% CO₂. Cells were routinely passaged at 80% confluence using 0.25% trypsin-EDTA in HBSS (Biowest, L0931). All cell lines were tested for mycoplasma routinely to confirm negative contamination.

### Transient transfection

For Co-IP and mass spectrometry experiments, HEK293T cells were seeded in 100-mm dishes and transfected at 60–70% confluence using Polyethylenimine (PEI) as the transfection reagent. DNA and PEI were mixed at a 1:3 (w/w) ratio in serum-free medium, incubated for 15 min at room temperature, and then added dropwise to the cells. Cells were harvested 48 h post-transfection. For immunofluorescence experiments, U2OS cells were seeded onto glass coverslips in 24-well plates at 15– 20% confluence and transfected at approximately 30% confluence using PEI, as described above. Cells were processed for immunofluorescence 48 h post-transfection. For HaloTag experiments, U2OS cells were co-transfected with the Myo16-HaloTag construct of interest and pLJC5-3XHA-EGFP-Pex26 at a 1:1 DNA ratio.

### Co-immunoprecipitation

HEK293T cells transiently expressing Myo16FL-EGFP, Myo16ΔANK-EGFP, Myo16ΔTail-EGFP, or EGFP alone were lysed 48 h post-transfection in native lysis buffer containing 50 mM Tris-HCl pH 7.5, 150 mM NaCl, 1% IGEPAL CA-630 (Sigma-Aldrich, I8896), 0.5% sodium deoxycholate (Sigma-Aldrich, D6750), 1 mM DTT, 1 mM PMSF, 1× protease inhibitor cocktail (APExBIO, K1024). Lysates to trap protein interactors (2 × 10⁶ cells ∼ 0.5 mg) from untransfected HEK293T or SK-N-SH cells were clarified by centrifugation at 17,000 × g for 20 min at 4°C. Co-IP was performed under native conditions (4°C for 120 min) using α-GFP antibody-conjugated beads (Proteintech, ChromoTek GFP-Trap® Magnetic Agarose #gtma). Two biological replicates were collected for each condition. For reverse Co-IP validation of the Myo16–LonP2 interaction, SK-N-SH cell lysates were immunoprecipitated using an α-LonP2 antibody, and eluates were immunoblotted with an α-Myo16 antibody. Conditions for reverse Co-IP were identical to those for Myo16-EGFP constructs.

### Mass spectrometry sample preparation and data analysis

Following α-GFP co-immunoprecipitation of HEK293T lysates expressing Myo16FL-EGFP, Myo16ΔANK-EGFP, Myo16ΔTail-EGFP, or EGFP alone, bound proteins were eluted from the beads using low-pH glycine buffer 100 mM glycine, pZ-stackH 3.0. Eluates were loaded onto SDS-PAGE gels and separated briefly to concentrate the protein material. Gel lanes were excised and subjected to in-gel digestion with trypsin as described previously ^47^. The resulting peptides were desalted using C18 StageTips ^48^. Peptides were analyzed on a Q-Exactive Plus mass spectrometer, Thermo Scientific, Bremen, Germany, coupled online to an RSLC nano-uHPLC system, Ultimate 3000, Thermo Scientific. Samples were loaded onto a PepMap100 C18 trap column, 100 μm × 2 cm, in 2% acetonitrile and 0.1% formic acid at a flow rate of 15 μl/min. Peptides were separated on a PepMap100 C18 analytical column, 75 μm × 50 cm, 3 μm particle size, 100 Å pore size, at 300 nl/min. Mobile phase A consisted of 2% acetonitrile and 0.1% formic acid, and mobile phase B consisted of 80% acetonitrile and 0.1% formic acid. Peptides were eluted using the following gradient: 2.5% B from 0–2 min, 2.5–7.5% B from 2–3 min, 7.5–37.5% B from 3–33 min, 37.5–42.5% B from 33–36 min, 42.5–99% B from 36–41 min, 99% B from 41–47 min, and 99–2.5% B from 47–48 min. Peptides were ionized using a Thermo nano-electrospray source with a distal-coated fused-silica emitter and a spray voltage of approximately 1.7–2.1 kV. The Q-Exactive Plus was operated in data-dependent acquisition mode. Full MS scans were acquired in the Orbitrap over m/z 375–1575 at a resolution of 70,000, with an AGC target of 3 × 10⁶ and a maximum injection time of 54 ms. The 12 most intense multiply charged precursor ions (z ≥ 2) were selected for HCD fragmentation using a 1.8 Da isolation window, a normalized collision energy of 27%, a resolution of 17,500, an AGC target of 1 × 10⁵, and a maximum injection time of 60 ms. Dynamic exclusion was set to 15 s. LC-MS/MS data analysis was conducted using FragPipe v. 22.0 https://fragpipe.nesvilab.org/; ^49^ with the default Label-Free Quantification Match Between Runs (LFQ-MBR) settings. The search enzyme was set to trypsin, allowing up to two missed cleavages. Variable modifications included methionine oxidation and protein N-terminal acetylation, while carbamidomethylation of cysteine was set as a fixed modification. Search was performed against human protein sequences from UniProt (Taxon ID: 9606, 20384 reviewed sequences, downloaded on 24/8/2022), supplemented with known contaminants and decoy sequences.

Further analysis was performed using Perseus version 2.0.9.0 ^50^. MaxLFQ intensities were log₂-transformed, and proteins annotated as *Homo sapiens* were retained for analysis ^51^. For each pairwise comparison, proteins were retained if valid intensity values were available in all samples of at least one of the two compared conditions. Remaining missing values were imputed using the Perseus normal-distribution-based imputation procedure (width = 0.3, downshift = 1.8). Differential protein recovery was assessed using an unpaired two-sample Student’s t-test with permutation-based false discovery rate (FDR) correction (FDR < 0.05, S0 = 0.1). Comparisons of Myo16FL-EGFP versus EGFP were one-sided; comparisons of Myo16FL-EGFP versus Myo16ΔANK-EGFP or Myo16ΔTail-EGFP were two-sided. Volcano plots were generated in Perseus with the Student’s t-test difference on the x-axis and −log₁₀ p-value on the y-axis. Gene Ontology (GO) Cellular Component enrichment analysis of enriched proteins was performed using ShinyGO ^52^. Because the analysis included measurements from two independent biological preparations and additional lysate-incubation conditions derived from one preparation, the statistical comparisons were used to explore candidate Myo16-associated proteins.

To assess the effects of the different purification conditions on protein recovery, the original FragPipe MaxLFQ intensities were analyzed before protein filtering and missing-value imputation. For each Myo16 construct, the directly purified sample from the second biological preparation was compared with the corresponding sample from the first biological preparation and with samples obtained following incubation of immobilized Myo16 with additional HEK293T or SK-N-SH cell lysates. Differences in protein detection were evaluated using the Jaccard similarity index, defined as the number of proteins quantified in both samples divided by the total number quantified in either sample. Differences in protein abundance were assessed by calculating the absolute differences in log₂-transformed MaxLFQ intensities for proteins quantified in both samples of each comparison. The recovery of selected Myo16-associated proteins was examined using their individual MaxLFQ intensities across the purification conditions. These analyses were descriptive and did not involve missing-value imputation or statistical significance testing.

### Structural modeling

Protein complexes were predicted with AlphaFold 3 using the AlphaFold Server ^40^. Human sequences were obtained from UniProt: Myo16 (Q9Y6X6), PP1cβ (PPP1CB; P62140), VWA8 (A3KMH1), LonP2 (Q86WA8), LonP1 (P36776), PMP70 (ABCD3; P28288), and Pex14 (O75381). Construct boundaries are given in Figs. S8–S10. PP1cβ was modeled with two Mn²⁺ ions, and mature VWA8 and LonP1 lacked their mitochondrial targeting sequences (residues 1–28 and 1–67, respectively). Each condition was run with one to four independent random seeds, each yielding five models. Every Myo16–partner chain pair was rescored from the raw output using the chain-pair interface-predicted TM-score (ipTM); ipSAE, calculated from the predicted aligned error (PAE) matrix with a 10 Å cutoff in both directions, taking the maximum ^41^; the minimum inter-chain PAE; and the number of confident contacts (residue pairs with a Cβ–Cβ distance < 8 Å, Cα for glycine, and PAE < 10 Å in both directions). Residues were numbered according to the full-length proteins. Predicted interfaces were evaluated using chain-pair ipTM and ipSAE scores, together with the number of confident inter-chain contacts and the reproducibility of the predicted interface across independent seeds. Higher scores indicate greater confidence in the predicted relative positioning of the protein chains but do not establish direct binding. Pairs with chain-pair ipTM ≥ 0.6 and ipSAE ≥ 0.5 were considered confident interfaces. Pairs with intermediate scores (ipTM 0.4–0.6 and ipSAE 0.2–0.5, reproducible across seeds) were considered potential interfaces requiring experimental validation. Pairs with ipSAE < 0.1 and few or no confident contacts were interpreted as providing no structural support for an interaction. Values reported in the text correspond to the top-ranked model from each independent seed.

### SDS-PAGE and immunoblotting

Cells were lysed in RIPA-like buffer (50 mM Tris-HCl pH 7.5, 150 mM NaCl, 1% SDS [Sigma-Aldrich, L4509], 1% Triton X-100 [Sigma-Aldrich, X100], 1× protease inhibitor cocktail), and total protein concentration was determined by the BCA assay using BSA standards (0.015–2 mg/ml). Equal amounts of protein (30–50 μg per lane) were resolved by SDS-PAGE on 7–8% polyacrylamide gels and transferred to PVDF membranes (Merck Millipore, MMIPVH00010) using the eBlot L1 Fast Wet Transfer System (GenScript). Membranes were blocked for 1 h at room temperature in 5% non-fat dry milk in TBST (20 mM Tris pH 7.5, 150 mM NaCl, 0.1% Tween-20), incubated with primary antibody overnight at 4°C or 2 h at room temperature (see Table 1), washed four times in TBST, incubated with HRP-conjugated secondary antibody for 1 h at room temperature, and detected by enhanced chemiluminescence using an in-house luminol/p-coumaric acid reagent. Images were acquired on an ImageQuant LAS4000 system (GE Healthcare).

**Table 1.** Primary and secondary antibodies used for immunoblotting.

| **Antibody** | **Source (cat. no.)** | **Dilution** | **Incubation** |
|---|---|---|---|
| Rabbit α-Myo16 | Abcam (ab122620) | 1:500 | 16 h 4°C |
| Rabbit α-Myo16 | LSBio (LS-C808090) | 1:1000 | 16 h 4°C |
| Mouse α-HaloTag | Promega (G9211) | 1:1000 | 16 h 4°C |
| Rabbit α-LonP2 | Proteintech (18035-1-AP) | 1:1000 | 16 h 4°C |
| Rabbit polyclonal α-Pex14 | Proteintech (10594-1-AP) | 1:1000 | 16 h 4°C |
| Mouse α-actin | Merck (A1978) | 1:1000 | 2 h RT |
| α-Mouse IgG HRP-linked | Merck (NXA931V) | 1:10,000 | 1 h RT |
| α-Rabbit IgG HRP-linked | Merck (A0545) | 1:10,000 | 1 h RT |

### Immunofluorescence

Cells were seeded onto sterilized glass coverslips at 15–20% confluence 24 h before fixation (or at a lower density when transfection was planned, 48 h prior). On the day of fixation, coverslips were washed four times with ice-cold TBS (14 mM Tris-HCl, 5 mM Tris-Base, 150 mM NaCl, pH 7.4), fixed for 10 min at room temperature in 4% paraformaldehyde (Thermo Fisher/Alfa Aesar, 043368.9M) in MES-based high-salt buffer (50 mM MES pH 6.1, 690 mM KCl, 15 mM MgCl₂, 10 mM EGTA) supplemented with 7.8% sucrose, and then washed four times in TBSTm (TBS + 0.3% Triton X-100).

Coverslips were blocked overnight at 4°C in 10% BSA in TBST. Primary antibodies (see Table 2) were applied in blocking solution for 2 h at room temperature (1.5 h for α-Pex14), followed by three 5-min washes in TBST. Alexa Fluor-conjugated secondary antibodies (1:250 in blocking solution; see Table 2) were applied for 1 h at room temperature. Nuclei were counterstained with Hoechst-33258 (included in the third wash, 15 min incubation). Coverslips were mounted in Fluoromount-G (Southern Biotech, 0100-01) on glass slides.

**Table 2.** Antibodies used for immunofluorescence.

| **Antibody** | **Source (cat. no.)** | **Dilution** | **Incubation** |
|---|---|---|---|
| Rabbit polyclonal α-Myo16 | LSBio (LS-C808090) | 1:250 | 2 h RT |
| Mouse monoclonal α-PMP70 | Merck (SAB4200181) | 1:250 | 2 h RT |
| Mouse monoclonal α-Tom20 | Santa Cruz Biotechnology (sc-17764) | 1:250 | 2 h RT |
| Rabbit monoclonal α-Myo19 | Abcam (ab174286) | 1:250 | 2 h RT |
| Rabbit polyclonal α-Pex14 | Proteintech (10594-1-AP) | 1:200 | 1.5 h RT |
| Donkey α-mouse IgG Alexa Fluor 488 | Abcam (ab150109) | 1:250 | 1 h RT |
| Donkey α-rabbit IgG Alexa Fluor 647 | Abcam (ab150063) | 1:250 | 1 h RT |

### HaloTag TMR labeling

For experiments using HaloTag-conjugated Myo16 constructs, cells on coverslips were incubated with 5 μM HaloTag TMR ligand (Promega, G825B) in complete culture medium for 15 min at 37°C with 5% CO₂. The ligand-containing medium was replaced with fresh warm medium; this wash was repeated twice (three exchanges total). Cells were incubated for a further 30 min in complete medium to allow clearance of unbound ligand before proceeding to fixation as described above.

### Confocal microscopy

Fixed samples were imaged on a Zeiss LSM 710 Axio Observer scanning confocal microscope equipped with a Plan-Apochromat 63×/1.4 NA oil DIC M27 objective. A pinhole of 1.12 Airy units (corresponding to 1 μm optical section thickness) was used throughout. Images were acquired at 1024 × 1024-pixel resolution with 16-bit depth. Z-stacks were collected at 1 μm optical section thickness with 0.5 μm overlap. A line average of 4 was applied for endogenous immunostaining experiments and 2 for overexpression experiments.

For endogenous dual-immunostaining experiments (α-Myo16 paired with α-PMP70, α-Tom20, or α-Myo19): 488 nm, 633 nm, and 405 nm laser lines were used. Alexa Fluor 488 was detected with a PMT detector (493–797 nm, gain 600, offset 0); Alexa Fluor 647 was detected with a GaAsP PMT (638–800 nm, gain 530; gain 650 for an α-Myo19 sample); Hoechst was detected with a PMT detector (410–585 nm, gain 600–650, offset 0).

For Myo16-EGFP and α-Pex14 localization experiments: 488 nm, 633 nm, and 405 nm laser lines. EGFP was detected with a GaAsP PMT (493–800 nm, gain 580, offset 0); Alexa Fluor 647 with a PMT (652–797 nm, gain 750, offset −9); and Hoechst with a PMT (410–585 nm, gain 580, offset 0). For Myo16-HaloTag (TMR) + Pex26-EGFP experiments: 543 nm, 488 nm, and 405 nm laser lines were used. TMR was detected with a GaAsP PMT (493–800 nm, gain 790, offset 0); EGFP with a GaAsP PMT (493–800 nm, gain 750, offset -3); and Hoechst with a PMT (410–585 nm, gain 650, offset 0).

### Colocalization analysis

Colocalization analysis was performed using the colocalization module in ZEISS ZEN Blue software (version 3.6). For each z-stack section, channel-specific intensity thresholds were manually set to exclude background, low-intensity nonspecific signal, and nuclear bleed-through in the marker channels. Three quantitative metrics were computed ^53,54^: (i) the Pearson correlation coefficient (PCC), which measures the linear intensity relationship between two channels across all pixels (range −1 to +1); (ii) the Manders overlap coefficient (MOC), which quantifies co-occurrence of signal above threshold, independent of linear proportionality (range 0 to +1); and (iii) the Manders colocalization coefficients MCC₁ and MCC₂, representing the fraction of channel 1 signal overlapping with channel 2 and vice versa, respectively. Colocalization pixel masks were generated using the Cut Mask function in ZEN and overlaid on the original images for spatial visualization. Fluorescence intensity–distance line plots were generated using the ZEN profile tool along regions of interest indicated by white arrows in the corresponding figure panels.

### Statistical analysis

Statistical comparisons of colocalization parameters were performed in GraphPad Prism (version 10.1.0). Normality was assessed using the Shapiro-Wilk test, and parametric or nonparametric statistical tests were selected according to the data distribution. For two-group comparisons in SK-N-SH cells: unpaired t-test when standard deviations were similar; Welch’s t-test when standard deviations differed significantly; Mann-Whitney test for non-normally distributed data.

## Author contributions

J.Q., L.S., O.K., and A.H. conceived the study and wrote the manuscript. J.Q. and L.S. performed all microscopy imaging, image analysis, and biochemical assays. N.W.M. generated the constructs and performed proteomics experiments. O.K. and A.H. supervised the project and acquired funding. A.H. performed the AF3 analysis. All authors reviewed and approved the final manuscript.

## Acknowledgements

We thank Dr. Nitsan Dahan for his assistance with the fluorescent microscopy.

## Data and resource availability

Data and resource availability: All relevant data and details of resources can be found within the article and its supplementary information.

The mass spectrometry proteomics data have been deposited to the ProteomeXchange Consortium via the PRIDE ^55^ partner repository with the dataset identifier PXD088319 and 10.6019/PXD088319

## Supplementary Figures

**Figure S1.**
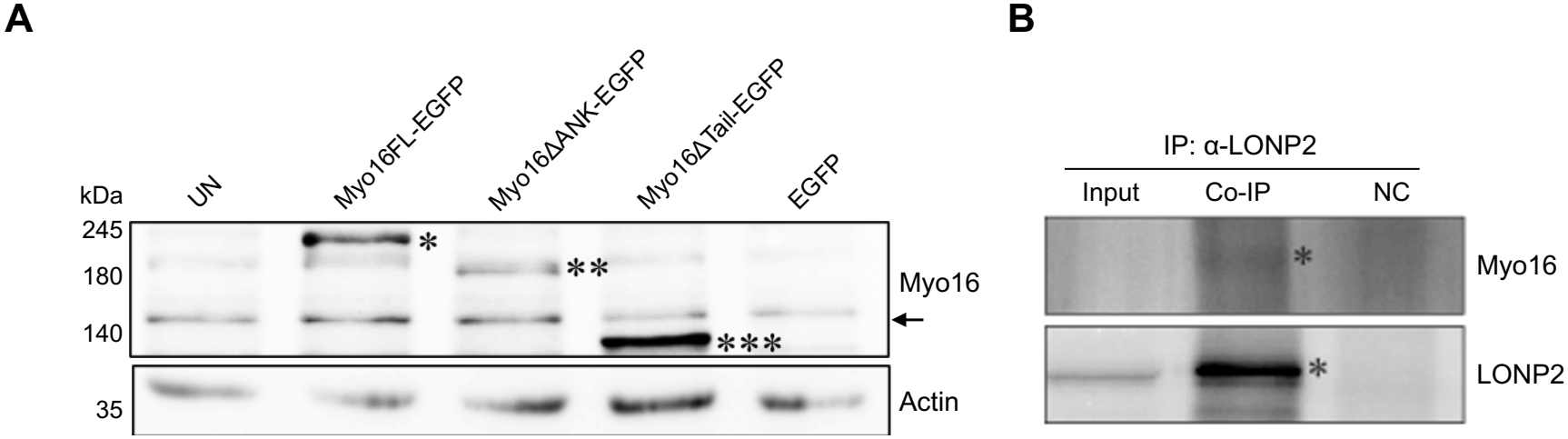
Expression of Myo16-EGFP constructs in HEK293T cells and co-immunoprecipitation of endogenous Myo16 with LONP2 in SK-N-SH cells. **(A)** Immunoblot of HEK293T cell lysates after transient expression of Myo16FL-EGFP, Myo16ΔANK-EGFP, Myo16ΔTail-EGFP, or EGFP alone; UN, untransfected cells. The membrane was probed with α-Myo16, and α-actin served as a loading control. Asterisks mark Myo16FL-EGFP (*), Myo16ΔANK-EGFP (**), and Myo16ΔTail-EGFP (***); a nonspecific band (“**→**”∼150 kDa) is present in all lanes, including untransfected and EGFP-only cells. Molecular mass markers (kDa) are shown on the left. **(B)** Co-immunoprecipitation from untransfected SK-N-SH cell lysates using an α-LONP2 antibody, immunoblotted for Myo16 (top) and LONP2 (bottom). Input, whole-cell lysate; Co-IP, α-LONP2 immunoprecipitate; NC, negative control (beads without antibody). Asterisks mark co-precipitated endogenous Myo16 and immunoprecipitated LONP2 in the Co-IP lane. Data are representative of N = 2 biological replicates.

**Figure S2.**
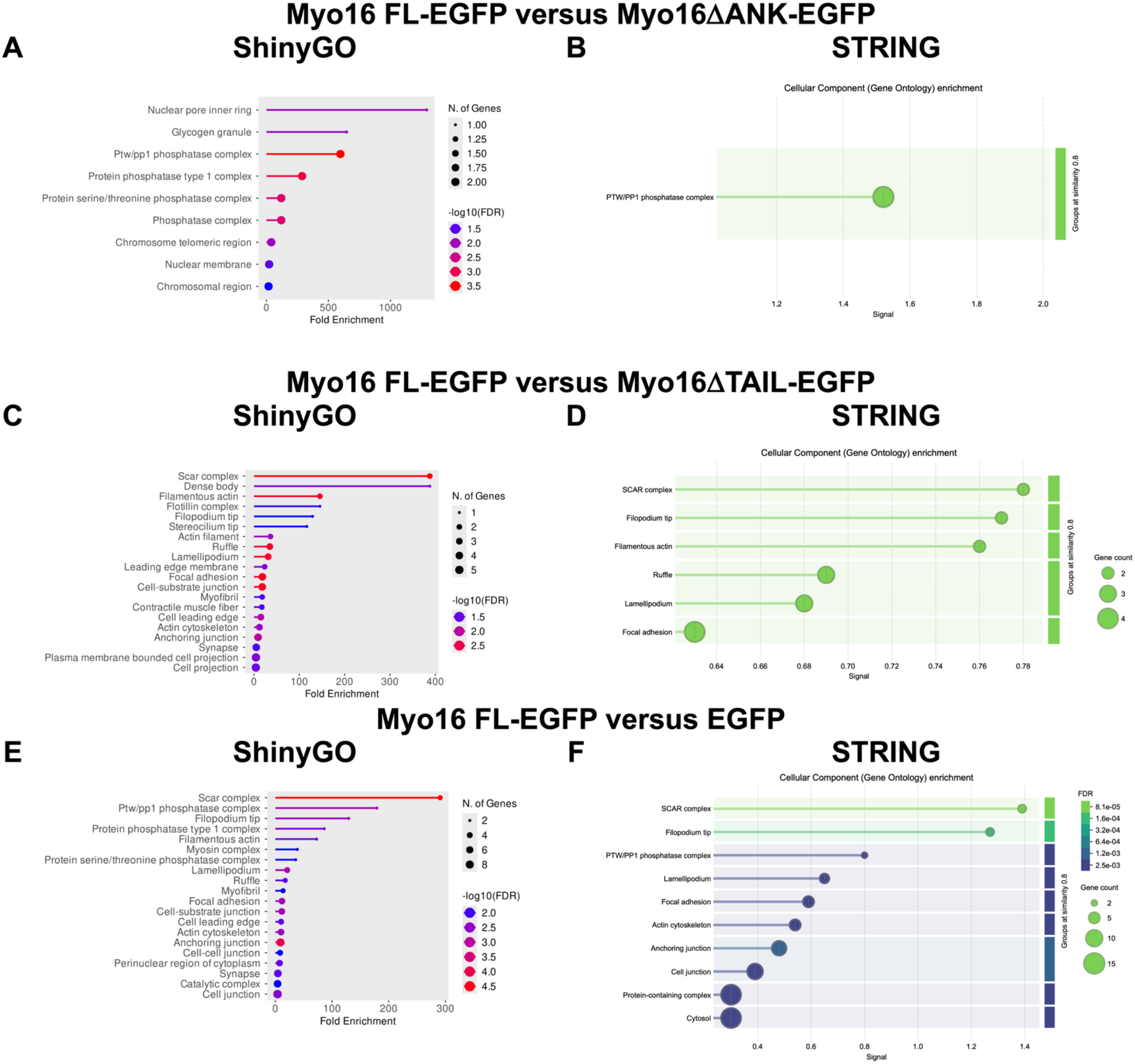
Gene Ontology Cellular Component enrichment of the Myo16 interactome. Functional enrichment analysis of Myo16-associated proteins, showing the top overrepresented GO Cellular Component terms identified with ShinyGO **(A, C, E)** and STRING **(B, D, F)** for each pairwise comparison. In the ShinyGO plots **(A, C, E)**, the x-axis shows fold enrichment, dot size represents the number of contributing genes (N. of Genes), and dot color encodes statistical significance (−log_10_ FDR), as indicated in the keys. In the STRING plots **(B, D, F)**, the x-axis shows the STRING enrichment signal (a weighted harmonic mean of the observed/expected ratio and −log_10_ FDR). Dot size represents the number of contributing genes (Gene count), dot color encodes FDR where indicated, and the vertical bars on the right group terms at a similarity threshold of 0.8. Enrichment was calculated against the whole human genome/proteome as background. Although the two tools differ in their scoring and in the number of terms retrieved, they identify largely overlapping components in each dataset. Across datasets, enrichment converges on the actin cytoskeleton and its protrusive machinery, including the SCAR/WAVE complex, filopodium tip, lamellipodium, ruffle and filamentous actin, together with cell-adhesion and junctional compartments (focal adhesion, cell-substrate junction, anchoring junction) and the PTW/PP1 phosphatase complex. This is consistent with a role for Myo16 at actin-rich, adhesion-coupled structures. **(A) and (B)** Myo16FL-EGFP versus Myo16ΔANK-EGFP. ShinyGO (A) identified enrichment of phosphatase complexes, including the PTW/PP1 phosphatase complex, protein phosphatase type 1 complex, protein serine/threonine phosphatase complex, and phosphatase complex, together with nuclear and chromosomal terms (nuclear pore inner ring, nuclear membrane, chromosome telomeric region, chromosomal region) and glycogen granule (fold enrichment up to ∼1,300, based on 1–2 genes per term). STRING (B) retrieved a single significantly enriched term, the PTW/PP1 phosphatase complex. **(C) and (D)** Myo16FL-EGFP versus Myo16ΔTAIL-EGFP. ShinyGO (C) identified enrichment of actin-based and protrusive structures, including the SCAR complex, dense body, filamentous actin, flotillin complex, filopodium and stereocilium tips, actin filament, ruffle, lamellipodium and leading-edge membrane, together with adhesion and contractile components (focal adhesion, cell-substrate junction, anchoring junction, myofibril, contractile muscle fiber) (fold enrichment up to ∼400). STRING (D) confirmed enrichment of the SCAR complex, filopodium tip, filamentous actin, ruffle, lamellipodium, and focal adhesion. **(E) and (F)** Myo16FL-EGFP versus EGFP. ShinyGO (E) identified enrichment of both the actin/protrusive machinery (SCAR complex, filopodium tip, filamentous actin, lamellipodium, ruffle, myosin complex) and phosphatase complexes (PTW/PP1 phosphatase complex, protein phosphatase type 1 complex, protein serine/threonine phosphatase complex), together with adhesion and junctional terms (focal adhesion, cell-substrate, anchoring and cell-cell junctions) (fold enrichment up to ∼300). STRING (F) recovered the same principal components: the SCAR complex and filopodium tip showed the strongest signal, followed by the PTW/PP1 phosphatase complex, lamellipodium, focal adhesion, actin cytoskeleton, and anchoring and cell junctions. The AP-MS analysis included two independently prepared biological samples for each Myo16 construct, together with additional lysate-incubation conditions derived from one biological preparation. These additional conditions were not considered independent biological replicates. The EGFP control included two biological preparations.

**Figure S3.**
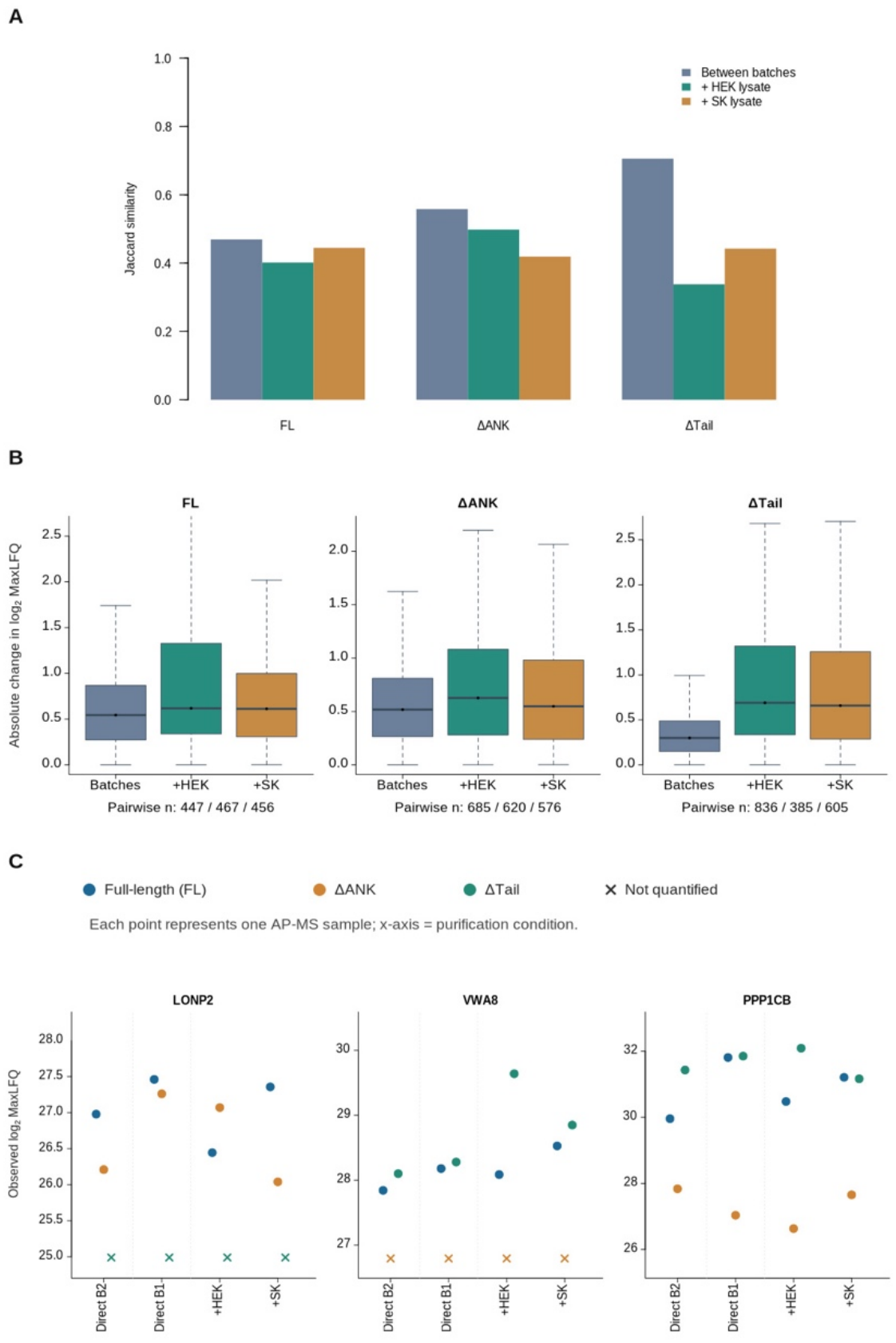
Effects of additional lysate incubation on Myo16-associated protein recovery. The protein recovery profiles of full-length Myo16 (FL), ankyrin-deleted Myo16 (ΔANK), and tail-deleted Myo16 (ΔTail) were examined across different affinity-purification conditions. For each construct, direct GFP-trap purification was performed using two independently prepared batches of transfected HEK293T cells (B1 and B2). Additional samples from B2 were generated by incubating immobilized Myo16 with lysates from untransfected HEK293T (+HEK) or SK-N-SH (+SK) cells. (**A**) Changes in the populations of quantified proteins across purification conditions. Bars indicate the Jaccard similarity index for direct purifications from the two biological batches (between batches), or between direct purification from B2 and the corresponding +HEK or +SK treatment. A value of 1 indicates identical sets of quantified proteins, whereas lower values indicate greater differences in protein detection. (**B**) Changes in the abundance of recovered proteins across the same sample comparisons. Boxplots show the distributions of absolute pairwise differences in log₂-transformed MaxLFQ intensities, calculated only for proteins quantified in both samples of each comparison. The central line indicates the median, boxes represent the interquartile range, and whiskers extend to 1.5 times the interquartile range. Outliers are omitted for clarity. The number of proteins included in each comparison is indicated below the corresponding plot, in the order shown on the x-axis. (**C**) Recovery of the selected Myo16-associated proteins LONP2, VWA8, and PPP1CB (PP1cβ) across the purification conditions. Each colored circle represents the measured log₂ MaxLFQ intensity for one Myo16 construct under the indicated condition. Blue, FL; orange, ΔANK; green, ΔTail. Direct B1 and Direct B2 represent independent biological preparations, whereas +HEK and +SK represent additional lysate-incubation conditions derived from B2. Crosses indicate proteins that were not quantified in the corresponding samples; their vertical positions are schematic and do not represent measured intensities. The y-axis range differs between proteins. All analyses were performed using the original, unfiltered FragPipe MaxLFQ data without missing-value imputation. The additional lysate-incubation conditions represent distinct biochemical treatments rather than independent biological replicates.

**Figure S4.**
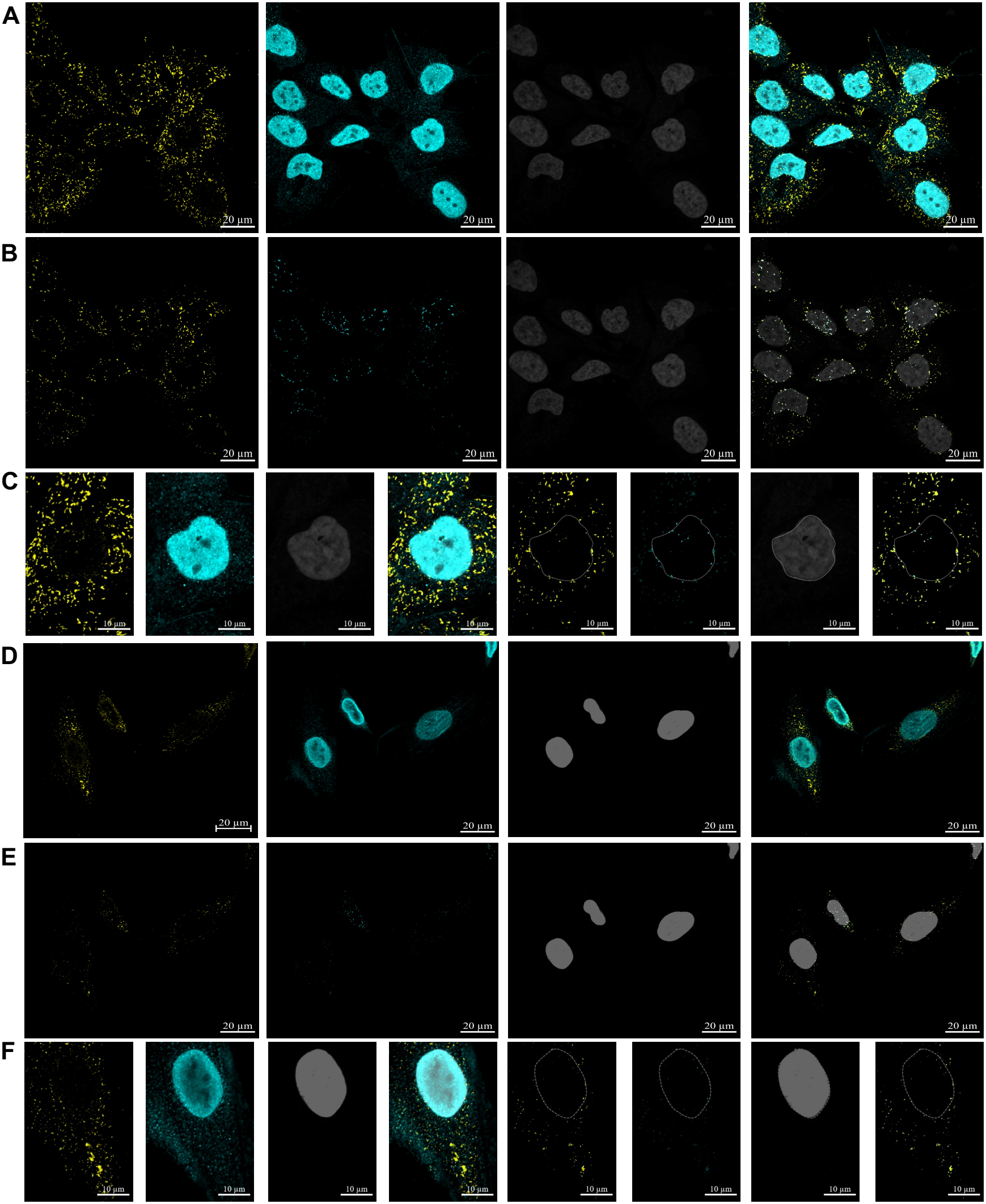
Extended confocal imaging and colocalization analysis of endogenous Myo16 and PMP70 in HepG2 and SK-N-SH cell lines (z-stack, 1 μm sections). Representative confocal sections from z-stacks show immunofluorescence for endogenous Myo16 (turquoise), the peroxisomal marker PMP70 (yellow), and Hoechst-stained nuclei (grey). **(A-C)** HepG2 hepatocellular carcinoma cells. **(D-F)** SK-N-SH neuroblastoma cells. PMP70 labeled discrete cytoplasmic puncta in both cell lines. Myo16 signal was detected in the nucleus, perinuclear region, and cytoplasm, with stronger cytoplasmic signal in SK-N-SH cells and more prominent nuclear/perinuclear signal in HepG2 cells. The upper rows show individual channels and merged images; the middle rows show colocalization masks generated after applying channel-specific intensity thresholds; and the lower rows show magnified regions with individual channels, merged images, and corresponding colocalization masks. In magnified colocalization panels, nuclei are not shown, but nuclear borders are outlined based on Hoechst staining. Scale bars: 20 μm for the full-field images in the upper rows; 10 μm for the magnified images and corresponding colocalization masks in the lower rows.

**Figure S5.**
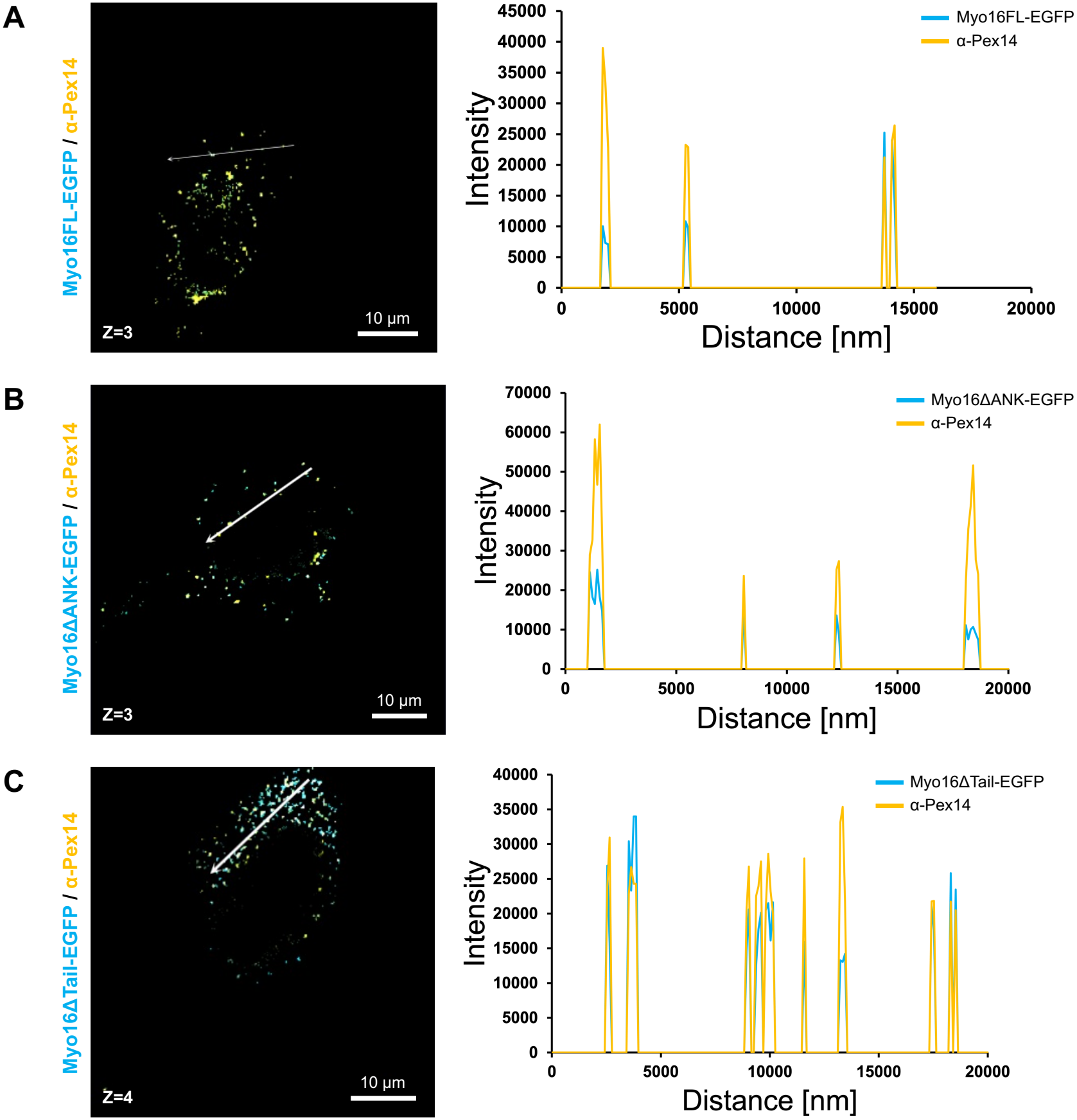
Colocalization masks and intensity–distance profiles of Myo16-EGFP constructs and Pex14 in U2OS cells. U2OS cells were transfected with **(A)** Myo16FL-EGFP**, (B)** Myo16ΔANK-EGFP, or **(C)** Myo16ΔTail-EGFP and immunostained for Pex14 (α-Pex14). Left: colocalization masks generated in ZEN from representative single confocal sections (1 µm optical thickness) after applying channel-specific intensity thresholds (as described for Figure 3). Only pixels above threshold in both channels are retained; Myo16-EGFP is shown in turquoise and Pex14 in yellow. Z indicates the section of the z-stack shown. Right: fluorescence intensity–distance profiles measured with the ZEN profile tool along the white arrow, with distance increasing from the tail to the head. Blue traces show the Myo16-EGFP construct and yellow traces show Pex14. Because the profiles are taken from the masks, the signal is zero except at colocalized pixels, and each Pex14 peak coincides with a Myo16-EGFP peak at the same position along the line. **(A, B)** In cells expressing Myo16FL-EGFP or Myo16ΔANK-EGFP, colocalized puncta are scattered through the perinuclear region and the cytoplasm, and Myo16-EGFP peaks are generally lower than the corresponding Pex14 peaks. **(C)** In cells expressing Myo16ΔTail-EGFP, colocalized puncta are concentrated in dense perinuclear clusters, and the profile shows more frequent coincident peaks, with Myo16-EGFP and Pex14 intensities of comparable amplitude. Scale bars: 10 µm.

**Figure S6.**
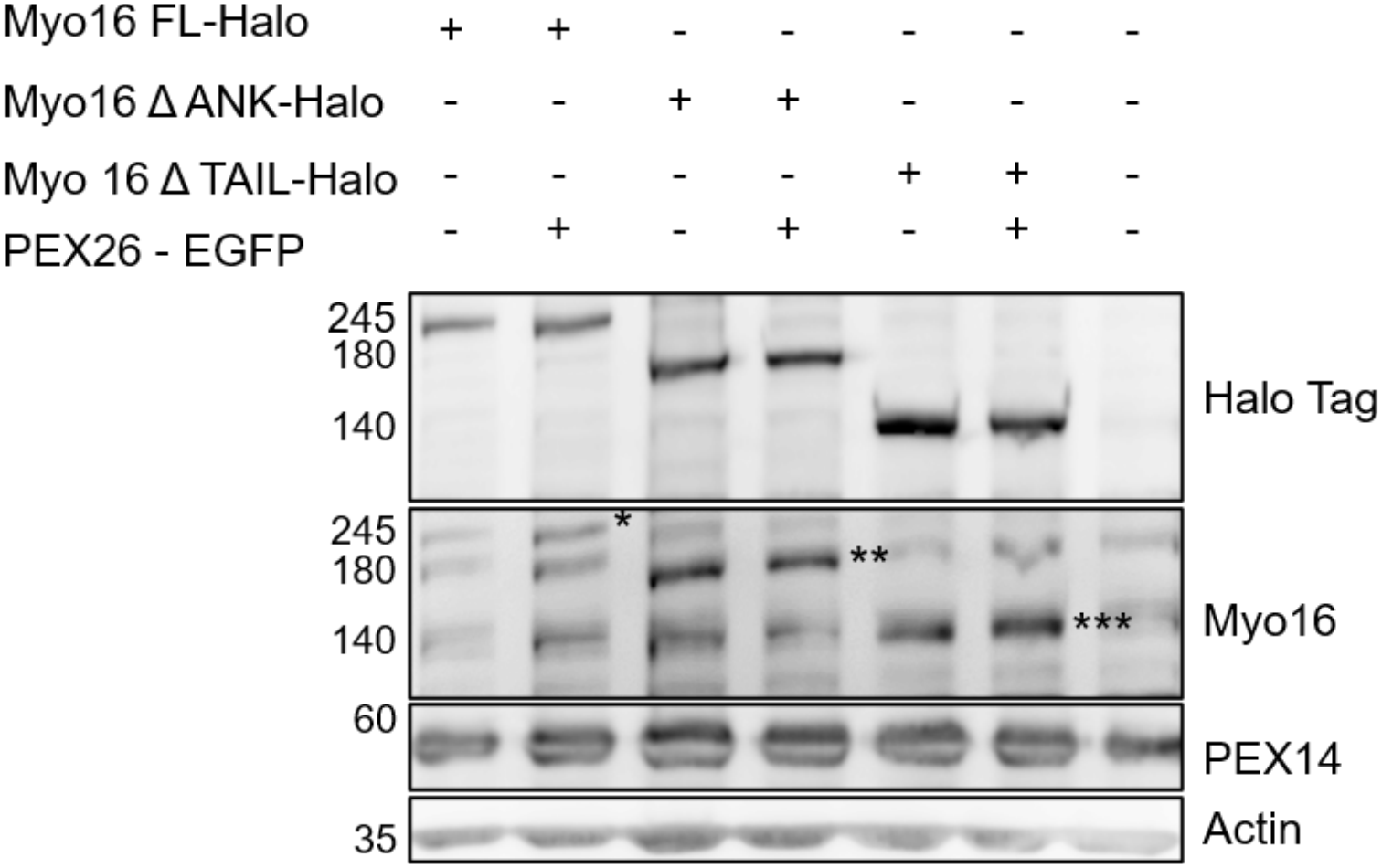
Immunoblot validation of the expression of Myo16-Halo and Pex26-EGFP constructs. U2OS cells were transfected with the indicated Myo16 constructs either alone or together with Pex26-EGFP (peroxisome marker). At 48 h post-transfection, cells were harvested, and whole-cell lysates were analyzed by SDS-PAGE (8% gel, 50 μg protein per lane), followed by immunoblotting with α-Myo16, α-HaloTag, and α-Pex14. α-actin is used as a loading control. The Myo16 region labels correspond as follows: Myo16FL-Halo (*), Myo16ΔANK-Halo (**), and Myo16ΔTail-Halo (***).

**Figure S7.**
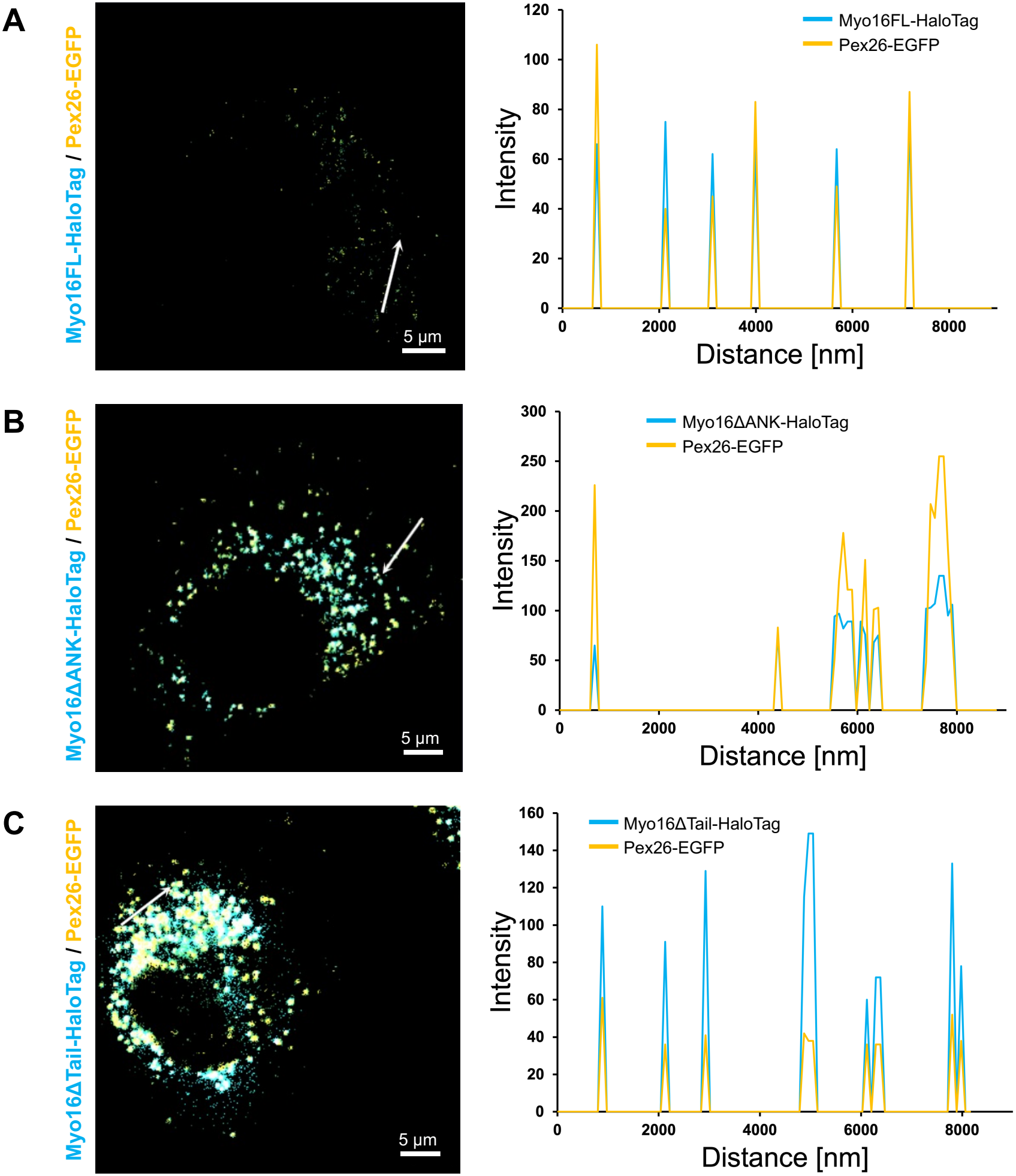
Colocalization masks and intensity–distance profiles of Myo16-HaloTag constructs and Pex26-EGFP in U2OS cells. U2OS cells were co-transfected with Pex26-EGFP and **(A)** Myo16FL-HaloTag, **(B)** Myo16ΔANK-HaloTag, or **(C)** Myo16ΔTail-HaloTag, and the HaloTag constructs were labeled with the HaloTag TMR ligand. Left: colocalization masks generated in ZEN from representative single confocal sections (1 µm optical thickness) after applying channel-specific intensity thresholds (as described for Figure 3). Only pixels above threshold in both channels are retained; Myo16-HaloTag is shown in turquoise and Pex26-EGFP in yellow. Right: fluorescence intensity–distance profiles measured with the ZEN profile tool along the white arrow, with distance increasing from the tail to the head. Blue traces show the Myo16-HaloTag construct and yellow traces show Pex26-EGFP. Because the profiles are derived from the masks, the signal is zero except at colocalized pixels, and each Pex26-EGFP peak coincides with a Myo16-HaloTag peak at the same position along the line. **(A)** In cells expressing Myo16FL-HaloTag, colocalized puncta are sparse and scattered throughout the cytoplasm. **(B)** In cells expressing Myo16ΔANK-HaloTag, colocalized puncta are distributed around the nucleus and in the cytoplasm. (**C)** In cells expressing Myo16ΔTail-HaloTag, colocalized puncta are concentrated in dense perinuclear clusters, and Myo16-HaloTag peaks are consistently higher than the corresponding Pex26-EGFP peaks. Intensity is expressed in arbitrary units (gray values) and distance in nm. Line plots are representative of n=10 cells. Scale bars: 5 µm.

**Figure S8.**
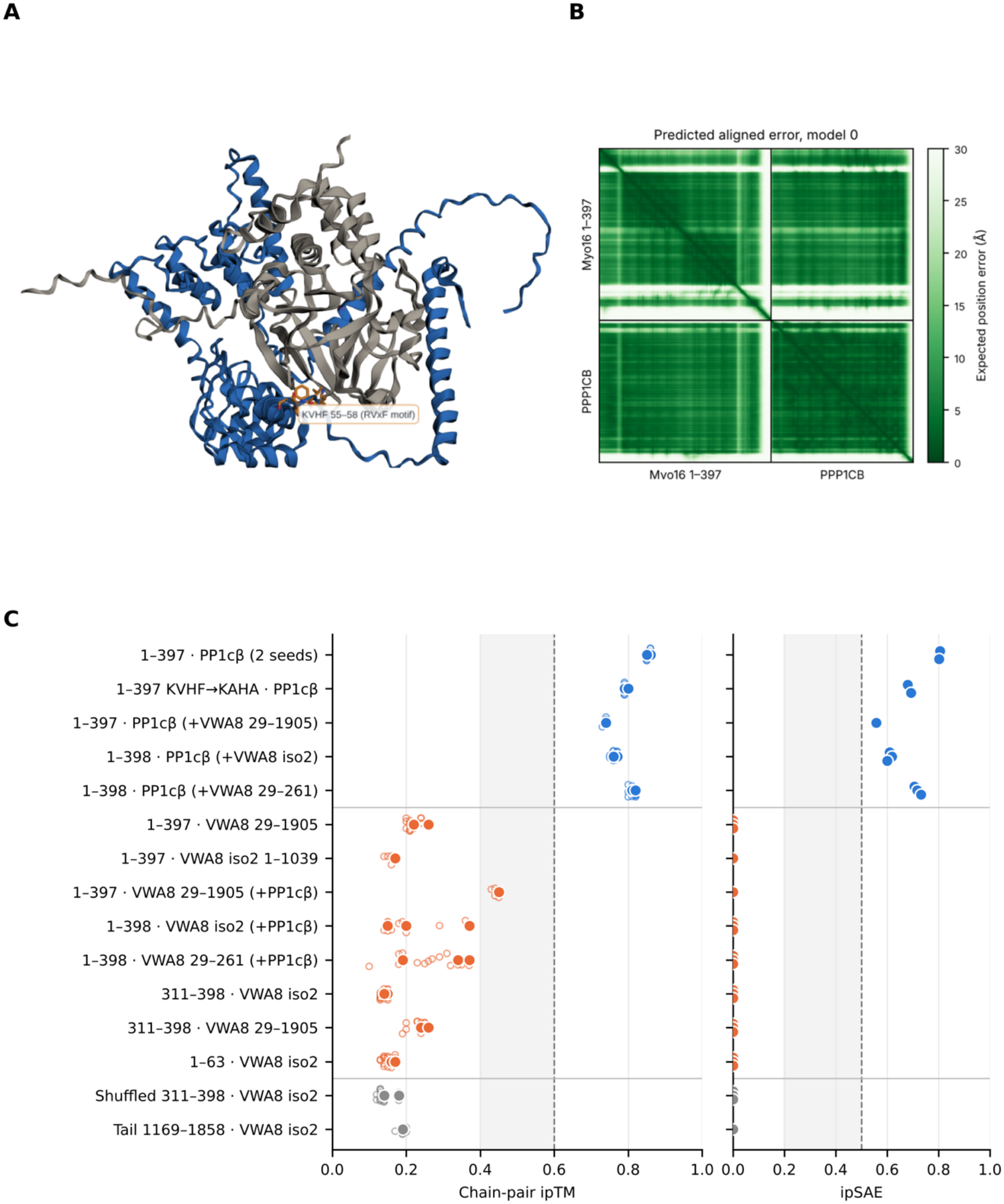
AlphaFold 3 modeling recovers the Myo16 ankyrin domain–PP1c interface but does not support a direct Myo16–VWA8 interface. **(A)** Top-ranked AlphaFold 3 (AF3) model of Myo16 1–397 (blue) with PP1cβ (PPP1CB, gray; two Mn²⁺ ions included). The KVHF⁵⁵⁻⁵⁸ RVxF-type motif is shown as sticks. **(B)** Predicted aligned error (PAE) map of the model in A. Dark off-diagonal blocks indicate that the two chains are placed confidently relative to each other. **(C)** Interface confidence for each Myo16 N-terminal construct–partner pair. Left, chain-pair interface predicted TM-score (ipTM); right, ipSAE (PAE cutoff 10 Å). Filled circles, top-ranked model of each seed; open circles, all five models of each seed. The shaded band marks the candidate range (ipTM 0.4–0.6; ipSAE 0.2–0.5) and the dashed line marks the confidence threshold (ipTM ≥ 0.6; ipSAE ≥ 0.5). Blue, PP1cβ (positive control); orange, VWA8 constructs (isoform 1, 29–1905; isoform 2, 1–1039; N-terminal region, 29–261); gray, controls (composition-matched shuffled Myo16 311–398, and the Myo16 tail 1169–1858). In three-chain jobs (+), the Myo16–PP1cβ and Myo16–VWA8 pairs were scored from the same models. Each condition was run with one to four independent seeds (five models per seed).

**Figure S9.**
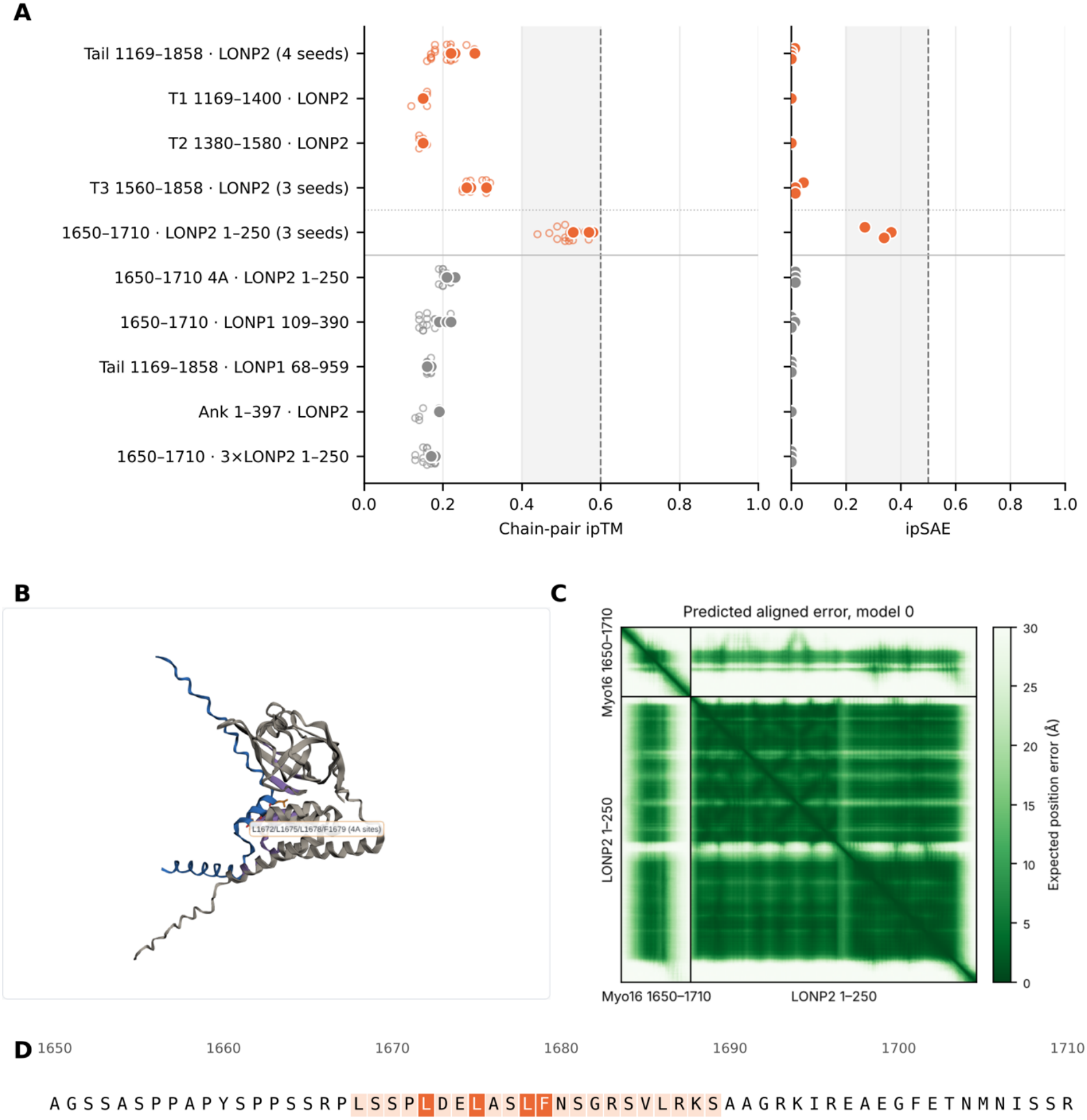
AlphaFold 3 modeling localizes a candidate LonP2-binding segment in the Myo16 C-terminal tail. **(A)** Interface confidence for the Myo16 tail (1169–1858) and progressively shorter tail fragments with LonP2 (orange), and for specificity controls (gray): the 1650–1710 peptide carrying L1672A/L1675A/L1678A/F1679A (4A), the paralog LonP1 (tail with mature LonP1 68–959; peptide with the corresponding LonP1 N-terminal domain, 109– 390), the Myo16 N-terminal domain (1–397) with LonP2, and the peptide with three copies of the LonP2 N-terminal domain. Symbols and thresholds as in Fig. S8C. **(B)** Top-ranked model of Myo16 1650–1710 (blue) bound to the LonP2 N-terminal domain (residues 1–250, gray). LonP2 residues in contact with the peptide are shown in purple, and the four residues mutated in the 4A control are shown as sticks. **(C)** PAE map of the model in B. **(D)** Sequence of Myo16 1650–1710. Shaded segment in contact with LonP2 in the models (1670–1688); filled residues mutated in the 4A control.

**Figure S10.**
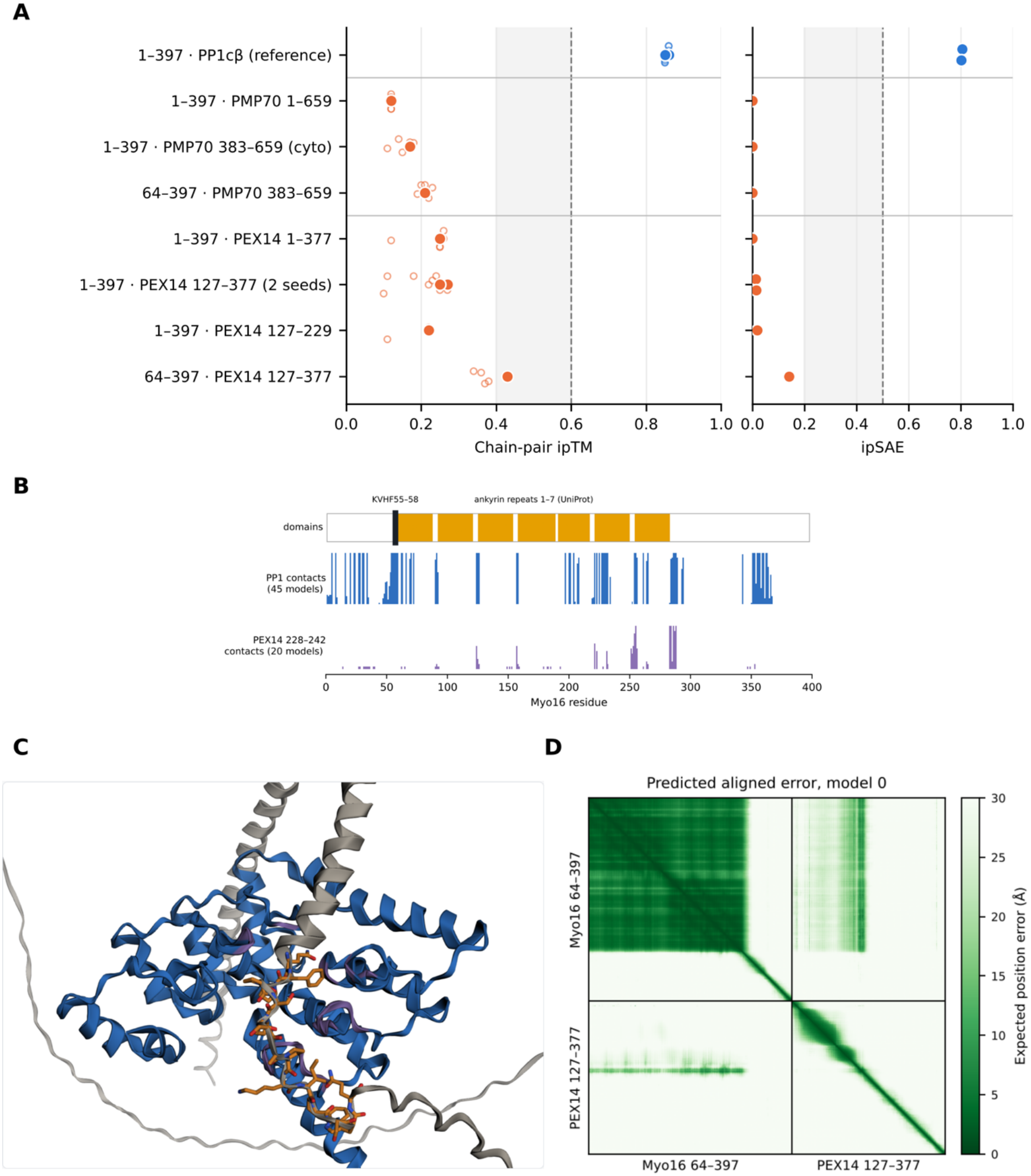
AlphaFold 3 modeling of the Myo16 N-terminal domain with the peroxisomal membrane proteins PMP70 and PEX14. **(A)** Interface confidence for Myo16 1–397, or 64–397 (lacking the MyPhoNE helix and KVHF⁵⁵⁻⁵⁸), with full-length PMP70 (ABCD3), its cytosolic nucleotide-binding domain (383–659), full-length PEX14, its cytosolic region (127–377), or its coiled-coil region (127–229). Myo16 1–397 with PP1cβ is shown for reference (blue). Symbols and thresholds as in Fig. S8C. No PMP70 or PEX14 condition reached the candidate threshold. **(B)** Myo16 residues contacting PP1cβ (blue; 45 wild-type models) or PEX14 228–242 (purple; 20 models), plotted along the Myo16 N-terminal domain. Bar height indicates the fraction of models in which each residue is in contact. **(C)** Top-ranked model of Myo16 64–397 (blue) with PEX14 127–377 (gray). PEX14 228–242 (QFPPSPSAPKIPSWQ) is shown as sticks, and the contacted ankyrin groove is shown in purple. **(D)** PAE map of the model in C. The single strip of lower error corresponds to PEX14 228–242 placed against the ankyrin domain; its confidence is below the candidate threshold.

---

**Table S1.** Colocalization analysis of MYO16 and PMP70.

| **<sup>1</sup>Under-threshold** |  |  |
| SK-N-SH | HepG2 | **Cell line** |
|---|---|---|
| -0.04 ± 0.02 | -0.09 ± 0.02 | **Pearson Correlation Coefficient (PCC)** |
| 0.73 ± 0.01 | 0.67 ± 0.01 | **Manders Overlap Coefficient (MOC)** |
| 0.023 ± 0.002 | 0.039 ± 0.005 | **Manders Colocalization Coefficient - 1<br>MCC<sub>Myo16(PMP70)</sub>** |
| 0.51 ± 0.04 | 0.44 ± 0.04 | **Manders Colocalization Coefficient - 2<br>MCC<sub>PMP70(Myo16)</sub>** |

**<sup>1</sup>**(n = 10 fields of view (FOVs) for HepG2 and n = 9 FOVs for SK-N-SH cells).

**Table S2:** Colocalization analysis for Myo16-Tom20.

| **<sup>1</sup>Under-threshold** |  |
|---|---|
| -0.12 ± 0.03 | **Pearson Correlation Coefficient (PCC)** |
| 0.78 ± 0.02 | **Manders Overlap Coefficient (MOC)** |
| 0.05 ± 0.01 | **Manders Colocalization Coefficient - 1<br>MCC<sub>Myo16(Tom20)</sub>** |
| 0.26 ± 0.06 | **Manders Colocalization Coefficient - 2<br>MCC<sub>Tom20(Myo16)</sub>** |

**<sup>1</sup>**(n = 10 fields of view (FOVs) for HepG2.

**Table S3.** Colocalization analysis of MYO19 and TOM20.

| **<sup>1</sup>Under-threshold** |  |  |
| SK-N-SH | HepG2 | **Cell line** |
|---|---|---|
| 0.24 ± 0.05 | 0.15 ± 0.02 | **Pearson Correlation Coefficient (PCC)** |
| 0.92 ± 0.004 | 0.92 ± 0.003 | **Manders Overlap Coefficient (MOC)** |
| 0.56 ± 0.09 | 0.68 ± 0.02 | **Manders Colocalization Coefficient - 1<br>MCC<sub>Myo19(Tom20)</sub>** |
| 0.60 ± 0.04 | 0.31 ± 0.03 | **Manders Colocalization Coefficient - 2<br>MCC<sub>Tom20(Myo19)</sub>** |

<sup>1</sup>(n = 12 fields of view (FOVs) for HepG2 and n = 5 FOVs for SK-N-SH cells).

## References

1. Odronitz, F. & Kollmar, M. Drawing the tree of eukaryotic life based on the analysis of 2,269 manually annotated myosins from 328 species. Genome biology 8, R196 (2007).

2. Sellers, J. R. Myosins: a diverse superfamily. Biochimica et biophysica acta 1496, 3–22 (2000).

3. Redowicz, M. J. Unconventional myosins in muscle. European journal of cell biology 86, 549–558 (2007).

4. Christensen, J. R. & Reck-Peterson, S. L. Hitchhiking Across Kingdoms: Cotransport of Cargos in Fungal, Animal, and Plant Cells. Annu. Rev. Cell Dev. Biol. 38, 155–178 (2022).

5. Quintero, O. A. et al. Human Myo19 is a novel myosin that associates with mitochondria. Current biology : CB 19, 2008–2013 (2009).

6. Shneyer, B. I., Ušaj, M. & Henn, A. Myo19 is an outer mitochondrial membrane motor and effector of starvation-induced filopodia. Journal of cell science 129, 543–556 (2016).

7. Ušaj, M. & Henn, A. Kinetic adaptation of human Myo19 for active mitochondrial transport to growing filopodia tips. Sci Rep 7, 11596 (2017).

8. Majstrowicz, K. et al. Coordination of mitochondrial and cellular dynamics by the actin-based motor Myo19. Journal of Cell Science 134, jcs255844 (2021).

9. Coscia, S. M. et al. Myo19 tethers mitochondria to endoplasmic reticulum-associated actin to promote mitochondrial fission. Journal of Cell Science 136, jcs260612 (2023).

10. Hammer, J. A. & Sellers, J. R. Walking to work: Roles for class v myosins as cargo transporters. Nature Reviews Molecular Cell Biology 13, 13–26 (2012).

11. Neuhaus, A., Eggeling, C., Erdmann, R. & Schliebs, W. Why do peroxisomes associate with the cytoskeleton? Biochimica et Biophysica Acta - Molecular Cell Research 1863, 1019–1026 (2016).

12. Peremyslov, V. V. et al. Identification of Myosin XI Receptors in Arabidopsis Defines a Distinct Class of Transport Vesicles. The Plant Cell 25, 3022–3038 (2013).

13. Peremyslov, V. V., Prokhnevsky, A. I. & Dolja, V. V. Class XI Myosins Are Required for Development, Cell Expansion, and F-Actin Organization in *Arabidopsis*. The Plant Cell 22, 1883–1897 (2010).

14. Sparkes, I. A., Teanby, N. A. & Hawes, C. Truncated myosin XI tail fusions inhibit peroxisome, Golgi, and mitochondrial movement in tobacco leaf epidermal cells: a genetic tool for the next generation. Journal of Experimental Botany 59, 2499–2512 (2008).

15. Fagarasanu, A. et al. Myosin-driven peroxisome partitioning in S. cerevisiae. J. Cell Biol. 186, 541–554 (2009).

16. Wanders, R. J. A. & Waterham, H. R. Biochemistry of mammalian peroxisomes revisited. Annu. Rev. Biochem. 75, 295–332 (2006).

17. Braverman, N. E., D’Agostino, M. D. & MacLean, G. E. Peroxisome biogenesis disorders: biological, clinical and pathophysiological perspectives. Dev. Disabil. Res. Rev. 17, 187–196 (2013).

18. Di Cara, F. & Savary, S. Peroxisomes and the nervous system: progress and challenges in neuroinflammation and cell-specific functions. Front. Mol. Neurosci. 19, 1745086 (2026).

19. Roczkowsky, A., Rachubinski, R. A., Hobman, T. C. & Power, C. Peroxisomes as emerging clinical targets in neuroinflammatory diseases. Front. Mol. Neurosci. 18, 1642590 (2025).

20. Collins, C. S., Kalish, J. E., Morrell, J. C., McCaffery, J. M. & Gould, S. J. The peroxisome biogenesis factors Pex4p, Pex22p, Pex1p, and Pex6p act in the terminal steps of peroxisomal matrix protein import. Mol. Cell. Biol. 20, 7516–7526 (2000).

21. Platta, H. W. & Erdmann, R. Peroxisomal dynamics. Trends Cell Biol. 17, 474–484 (2007).

22. Kikuchi, M. et al. Proteomic analysis of rat liver peroxisome: presence of peroxisome-specific isozyme of Lon protease. J. Biol. Chem. 279, 421–428 (2004).

23. Pomatto, L. C. D., Raynes, R. & Davies, K. J. A. The peroxisomal Lon protease LonP2 in aging and disease: functions and comparisons with mitochondrial Lon protease LonP1. Biol. Rev. Camb. Philos. Soc. 92, 739–753 (2017).

24. Bharti, P. et al. PEX14 is required for microtubule-based peroxisome motility in human cells. J. Cell Sci. 124, 1759–1768 (2011).

25. Castro, I. G. et al. A role for Mitochondrial Rho GTPase 1 (MIRO1) in motility and membrane dynamics of peroxisomes. Traffic 19, 229–242 (2018).

26. Schollenberger, L. et al. RhoA Regulates Peroxisome Association to Microtubules and the Actin Cytoskeleton. PLoS ONE 5, e13886 (2010).

27. Martinek, J. et al. ARP2/3 complex associates with peroxisomes to participate in pexophagy in plants. Nature Plants 9, 1874–1889 (2023).

28. Dawes, M. L., Haberlander, J. P., Islinger, M. & Schrader, M. The neurological pathology of peroxisomal ACBD5 deficiency -lessons from patients and mouse models. Front. Mol. Neurosci. 18, 1602343 (2025).

29. Patel, K. G., Liu, C., Cameron, P. L. & Cameron, R. S. Myr 8, a novel unconventional myosin expressed during brain development associates with the protein phosphatase catalytic subunits 1alpha and 1gamma1. The Journal of neuroscience : the official journal of the Society for Neuroscience 21, 7954–7968 (2001).

30. Kengyel, A. et al. Ankyrin domain of myosin 16 influences motor function and decreases protein phosphatase catalytic activity. Eur Biophys J 44, 207–218 (2015).

31. Telek, E. et al. The C-terminal tail extension of myosin 16 acts as a molten globule, including intrinsically disordered regions, and interacts with the N-terminal ankyrin. J. Biol. Chem. 297, 100716 (2021).

32. Yokoyama, K. et al. NYAP: a phosphoprotein family that links PI3K to WAVE1 signalling in neurons. The EMBO Journal 30, 4739–4754 (2011).

33. Roesler, M. K. et al. Myosin XVI Regulates Actin Cytoskeleton Dynamics in Dendritic Spines of Purkinje Cells and Affects Presynaptic Organization. Front. Cell. Neurosci. 13, 330 (2019).

34. Cameron, R. S. et al. Myosin16b: The COOH-tail region directs localization to the nucleus and overexpression delays S-phase progression. Cell motility and the cytoskeleton 64, 19–48 (2007).

35. Cameron, R. S., Liu, C. & Pihkala, J. P. S. Myosin 16 levels fluctuate during the cell cycle and are downregulated in response to DNA replication stress. *Cytoskeleton (Hoboken*, N.J.) 70, 328–348 (2013).

36. Liu, Y. F. et al. Autism and Intellectual Disability-Associated KIRREL3 Interacts with Neuronal Proteins MAP1B and MYO16 with Potential Roles in Neurodevelopment. PLOS ONE 10, e0123106 (2015).

37. Telek, E., Kengyel, A. & Bugyi, B. Myosin XVI in the Nervous System. Cells 9, 1903 (2020).

38. Luo, M. et al. Von Willebrand factor A domain-containing protein 8 (VWA8) localizes to the matrix side of the inner mitochondrial membrane. Biochemical and Biophysical Research Communications 521, 158–163 (2020).

39. Niwa, H. et al. A newly isolated Pex7-binding, atypical PTS2 protein P7BP2 is a novel dynein-type AAA+ protein. J. Biochem. 164, 437–447 (2018).

40. Abramson, J. et al. Accurate structure prediction of biomolecular interactions with AlphaFold 3. Nature 630, 493–500 (2024).

41. Dunbrack, R. L. What’s wrong with AlphaFold’s ipTM score and how to fix it. Preprint at 10.1101/2025.02.10.637595 (2025).

42. Pinheiro, A. S., Marsh, J. A., Forman-Kay, J. D. & Peti, W. Structural Signature of the MYPT1−PP1 Interaction. J. Am. Chem. Soc. 133, 73–80 (2011).

43. Kamijo, K., Taketani, S., Yokota, S., Osumi, T. & Hashimoto, T. The 70-kDa peroxisomal membrane protein is a member of the Mdr (P-glycoprotein)-related ATP-binding protein superfamily. J. Biol. Chem. 265, 4534–4540 (1990).

44. Okumoto, K. et al. The peroxisome counteracts oxidative stresses by suppressing catalase import via Pex14 phosphorylation. eLife 9, e55896 (2020).

45. Luo, M., Ma, W., Zapata-Bustos, R., Willis, W. T. & Mandarino, L. J. Deletion of Von Willebrand A Domain Containing Protein (VWA8) raises activity of mitochondrial electron transport chain complexes in hepatocytes. Biochemistry and Biophysics Reports 26, 100928 (2021).

46. Covill-Cooke, C., et al. Peroxisomal fission is modulated by the mitochondrial Rho-GTPases, Miro1 and Miro2. EMBO Rep 21, EMBR201949865 (2020).

47. Ziv, I. et al. A Perturbed Ubiquitin Landscape Distinguishes Between Ubiquitin in Trafficking and in Proteolysis. Molecular & Cellular Proteomics 10, M111.009753 (2011).

48. Rappsilber, J., Mann, M. & Ishihama, Y. Protocol for micro-purification, enrichment, pre-fractionation and storage of peptides for proteomics using StageTips. Nat. Protoc. 2, 1896–1906 (2007).

49. Kong, A. T., Leprevost, F. V., Avtonomov, D. M., Mellacheruvu, D. & Nesvizhskii, A. I. MSFragger: ultrafast and comprehensive peptide identification in mass spectrometry-based proteomics. Nat. Methods 14, 513–520 (2017).

50. Tyanova, S. et al. The Perseus computational platform for comprehensive analysis of (prote)omics data. Nat Methods 13, 731–740 (2016).

51. Tyanova, S., Temu, T. & Cox, J. The MaxQuant computational platform for mass spectrometry-based shotgun proteomics. Nat Protoc 11, 2301–2319 (2016).

52. Ge, S. X., Jung, D. & Yao, R. ShinyGO: a graphical gene-set enrichment tool for animals and plants. Bioinformatics 36, 2628–2629 (2020).

53. Bolte, S. & Cordelières, F. P. A guided tour into subcellular colocalization analysis in light microscopy. Journal of Microscopy 224, 213–232 (2006).

54. Dunn, K. W., Kamocka, M. M. & McDonald, J. H. A practical guide to evaluating colocalization in biological microscopy. American Journal of Physiology-Cell Physiology 300, C723–C742 (2011).

55. Perez-Riverol, Y. et al. The PRIDE database at 20 years: 2025 update. Nucleic Acids Res 53, D543–D553 (2025).

